# Individual-level across-channel loudness suppression in normal-hearing and hearing-impaired listeners: Modeling and prediction of aided consonant-in-noise identification

**DOI:** 10.64898/2026.12.05.771610

**Authors:** Yi Shen, Adam K. Bosen, Sara E. Harris, Brianna Ralston Chessik, Stephen T. Neely

**Author notes:** Correspondence: Yi Shen,.

## Abstract

Listeners with similar pure-tone audiograms vary widely in broadband loudness summation and aided speech-in-noise performance. Recent loudness modeling shows that accounting for mid-bandwidth loudness depression requires across-channel suppression beyond peripheral compression, but it remains unknown whether this mechanism varies substantially across individuals with hearing loss. The current study characterized individual-level across-channel suppression in normal-hearing (NH) and hearing-impaired (HI) adults and tested whether it predicts aided consonant-in-noise identification beyond audiometry, age, unaided performance, and pure-tone dynamic range. Multi-frequency categorical loudness scaling (CLS) data from 98 participants (31 NH, 67 HI; pure tones and 1/4- and 1-octave noise) and 20 independent NH participants (sinusoidally amplitude-modulated tones) were fitted with a compressive periphery paired with classical linear summation, global neural-ensemble averaging (NEA), or local divisive normalization. Both suppression formulations converged closely across bandwidths up to 1 octave, cutting bandwidth prediction error by 3.0 dB in fitted contours and 1.8 dB in cross-run validation relative to linear summation while recovering closely aligned individual suppression rankings (Spearman rank correlation = 0.96). Modeled suppression declined on average with hearing loss yet retained substantial individual variation unexplained by audiometric thresholds. Because single-run CLS reliability was limited (intraclass correlation = 0.39), two-run averages were evaluated against quick consonant-confusion (qVCV) outcomes. Two-run averaged suppression incrementally improved leave-one-out prediction of aided consonant identification with laboratory-fit hearing aids beyond clinical baselines (NEA −0.53 dB, false discovery rate q = 0.044; divisive normalization −0.40 dB, q = 0.044), with consistent directional gains with personal aids. Suppression was not significantly associated with unaided identification, and direct paired aided-versus-unaided slope contrasts were directional but not statistically significant (p = 0.079 with laboratory aids; p = 0.142 with personal aids). Together, these findings identify across-channel loudness suppression as a model-invariant behavioral dimension of supra-threshold hearing loss and motivate rapid, high-precision loudness-profiling protocols to test suppression-informed hearing-aid fitting prospectively.

## 1. Introduction

Clinical hearing-aid fitting remains anchored primarily to the pure-tone audiogram through validated prescriptive procedures such as NAL-NL2 (Keidser et al., 2011). Although audiometric thresholds establish the audibility floor across frequency, listeners with similar thresholds frequently exhibit large individual differences in supra-threshold loudness growth, loudness discomfort, and aided speech-in-noise performance (Brand and Hohmann, 2002; Oetting et al., 2016, 2018; Shen et al., 2026). Historically, individualized loudness profiling was limited by long test durations because standard Adaptive Categorical Loudness Scaling (ACALOS; Brand and Hohmann, 2002; ISO, 2006) estimates loudness growth one frequency at a time before fitting equal-loudness contours (ELCs; Oetting et al., 2014;

Rasetshwane et al., 2015; Trevino et al., 2016). Recent adaptive procedures have substantially lowered this barrier: interleaved Bayesian multi-frequency quick-Categorical Loudness Scaling (qCLS; Shen et al., 2018, 2024, 2026) recovers complete loudness profiles in roughly 5 minutes (100 trials), while mobile reinforced ACALOS (rACALOS; Xu et al., 2026) and categorical loudness scaling (CLS)-based calibration-offset estimation (Xu and Kollmeier, 2026) extend rapid CLS to smartphone-based home testing.

Despite these measurement advances, a fundamental mechanistic gap persists in how auditory models predict loudness across stimulus bandwidth. Classical energy-summation models pass acoustic signals through peripheral auditory filters, apply compressive nonlinearities, and integrate specific loudness linearly across critical bands (Zwicker and Scharf, 1965; Moore et al., 1997; Moore and Glasberg, 2004; Fastl and Zwicker, 2007). Under this framework, loudness remains constant within one critical band and increases monotonically once bandwidth exceeds one critical band, producing positive spectral loudness summation. In normal-hearing (NH) listeners, however, loudness matching and CLS studies consistently show that subcritical and moderately wide narrowband noises and multitone complexes require 2 to 8 dB higher levels to match an equal-level pure tone, an effect termed mid-bandwidth loudness depression (Leibold et al., 2007; Hots et al., 2013, 2014; Neely et al., 2026). Stationary loudness models predict zero subcritical difference, and dynamic loudness models (Chalupper and Fastl, 2002; Glasberg and Moore, 2002; Rennies et al., 2009) predict the opposite sign because temporal attack-release asymmetry emphasizes noise envelope peaks (Hots et al., 2013, 2016).

To evaluate whether cochlear nonlinearity explains mid-bandwidth loudness depression, Hots et al. (2016) measured adaptive loudness matches between bandpass noises (15 to 1620 Hz around 1500 Hz) and a 1500-Hz tone in 17 hearing-impaired (HI) listeners with flat sensorineural loss (35 to 75 dB HL, with steep outer-hair-cell [OHC]-type loudness growth in 16 of 17 ears). On average, HI listeners retained mid-bandwidth depression peaking near 3.5 dB at 810 Hz (attenuated relative to roughly 6 dB at 135 Hz in NH listeners; Hots et al., 2014) before reversing toward positive summation at 1620 Hz. Individual heterogeneity was pronounced: 6 of 17 HI ears showed no mid-bandwidth depression, whereas 11 showed depression up to more than 10 dB. Because a dual-resonance nonlinear (DRNL) cochlear filter (Plack et al., 2002) predicted only 0.5 to 2 dB of noise reduction, Hots et al. (2016) concluded that retrocochlear mechanisms contribute substantially to mid-bandwidth loudness depression.

Recent group-level NH modeling across multi-frequency CLS and loudness-matching datasets identified two minimal stages that account for these bandwidth and envelope effects (Neely et al., 2026; Shen and Neely, 2026). First, instantaneous pointwise compression of filterbank envelopes attenuates envelope peaks relative to troughs, explaining within-channel depression for subcritical 20-Hz sinusoidally amplitude-modulated (SAM) tones. Second, because off-frequency excitation spread under classical linear summation cancels within-channel depression, central across-channel suppression is required to unmask negative loudness effects for 1/4- and 1-octave noise while keeping resolved 1-octave SAM tones weakly positive. Among nine candidate central integration models evaluated over 250 Hz to 4 kHz (Shen and Neely, 2026), two emerged as leading formulations: global neural-ensemble averaging (NEA; Neely et al., 2026), which blends summed and peak channel activity via one weight parameter, and local divisive normalization (Carandini and Heeger, 2012), motivated by ventral cochlear nucleus and cortical wideband shunting inhibition (Winter and Palmer, 1995; Palmer et al., 1996; Oertel et al., 2011; Rabinowitz et al., 2011), which matched NEA on CLS while recovering positive summation for multitone complexes wider than 1 octave (Leibold et al., 2007).

Evaluating these loudness models at the individual listener level is relevant to understanding why aided supra-threshold listening varies widely among listeners with similar audiograms. Everyday amplified speech and background noise are broadband signals processed through wide-dynamic-range compression (WDRC). Listeners with weakened across-channel suppression may experience steeper broadband loudness summation than group-average prescriptions assume, potentially constraining aided supra-threshold consonant identification even after pure-tone audibility is restored. Testing whether individually recovered suppression parameters predict aided consonant-in-noise identification provides a behavioral foundation for generating hypotheses about future prospective hearing-aid fitting studies.

Focusing on individualized psychophysical modeling and aided consonant-in-noise outcomes, the current study addressed three questions: (1) Do individualized global NEA and local divisive normalization models improve individual bandwidth loudness prediction across NH and HI participants relative to classical summation, converge on consistent individual suppression profiles, and recover a group-level decline across hearing-loss tiers alongside wide variation unexplained by four-frequency pure-tone average (PTA4)? (2) Do individually recovered suppression indices incrementally predict aided consonant-in-noise identification on the quick consonant-confusion (qVCV) test (Hajicek et al., 2026) beyond audiometry, age, unaided performance, and pure-tone dynamic range, compared with unaided listening? (3) What is the respective predictive value of the jointly fitted peripheral recruiting fraction (*ρ*_i_) and scalar central gain (g_c,i_) relative to across-channel suppression, and what are the test-retest reliability limits of CLS-derived suppression estimates? In Sec. 2, we describe the behavioral datasets, individualized model equations, and validation analyses; in Sec. 3, we report loudness modeling accuracy and qVCV predictions; and in Sec. 4, we discuss convergence and equivalence of the two suppression formulations, interpretation of aided consonant identification, reliability requirements, and study limitations.

## 2. Materials and Methods

### 2.1 Behavioral datasets and participants

The current study performed secondary modeling analyses on two previously collected, publicly available, de-identified multi-frequency CLS datasets acquired with identical acoustic hardware and qCLS software at Boys Town National Research Hospital (BTNRH; Neely, 2026; Neely et al., 2026) and the University of Washington (UW; Shen and Neely, 2026). Original protocols were approved by the BTNRH and UW Institutional Review Boards, and written informed consent was obtained from all participants. Every observation in both datasets represents an independent participant contributing one monaural test ear (zero bilateral or within-participant clustering). Stimuli were generated at 44.1 kHz, routed through an RME Babyface Pro interface, and presented monaurally via an Etymotic ER-3A insert earphone. Ratings used the 11-category ISO 16832:2006 scale (0 to 50 categorical units [CU]; ISO, 2006) in a 100-trial adaptive qCLS procedure, and ELCs were fitted using the five-component model of Shen et al. (2024).

The BTNRH dataset (Neely, 2026; Hajicek et al., 2026) enrolled native English-speaking adults with normal otoscopy, normal middle-ear status (air-bone gaps ≤ 10 dB HL from 0.5 to 4 kHz and normal 226-Hz tympanometry), and either normal hearing or mild-to-moderate sensorineural loss. Participants completed qCLS across pure tones and 1/4- and 1-octave flat-spectrum noise (1-s duration, 200-ms ramps; one frozen noise token per condition). Of 99 participants with complete CLS data, a prespecified screening rule (> 40 dB mean absolute bandwidth effect at CU 22.5) excluded one HI participant with an ELC extrapolation artifact (PTA4 = 43.8 dB HL); automated contour-monotonicity and physiological-bounds screening corroborated this exclusion and flagged one additional HI ear solely at unmodeled 8 kHz without altering any conclusion (Table S6a). The resulting BTNRH sample comprised N = 98 independent participants (50 right ears, 48 left ears; ages 19 to 83 years, mean 53.5, SD 17.4; 52 females, 46 males): 31 NH participants (mean age 37.1, SD 15.1; PTA4 mean 8.7 dB HL, SD 4.7, range 0.0 to 18.8) and 67 HI participants (mean age 61.1, SD 12.5; PTA4 mean 31.5 dB HL, SD 12.9, range 11.2 to 81.2; median 28.8 dB HL). Detailed subgroup counts, including one severe-loss CLS-only participant (PTA4 = 81.2 dB HL) and 16 HI participants with PTA4 ≤ 20 dB HL and elevated high-frequency thresholds, appear in Supplementary Sec. S5.

For dose-response stratification, HI participants were split at median PTA4 (28.75 dB HL; five ties placed in the upper tier) into milder HI (n = 30; mean PTA4 20.8 dB HL, SD 4.8) and moderate HI (n = 37; mean 40.1 dB HL, SD 10.8) subgroups. Within the 98 participants, n = 92 (28 NH, 64 HI) completed two randomized CLS runs (Run 1 and Run 2) for all three stimulus conditions, enabling cross-run validation and test-retest reliability analyses; the remaining 6 participants completed one run. BTNRH qVCV consonant-in-noise records (Hajicek et al., 2026) were available for n = 64 HI participants tested unaided (mean PTA4 30.4 dB HL, SD 11.1), n = 39 tested with a laboratory-fit hearing aid (mean PTA4 36.8 dB HL, SD 8.7), and a nested subset of n = 26 of those same 39 participants also tested with their personal hearing aid (mean PTA4 39.3 dB HL, SD 8.2; 0 completed personal-aid testing alone). Complete subgroup demographics appear in Supplementary Sec. S4.

An independent UW NH cohort (N = 20 unique participants; ages 18 to 28 years, mean 20.9, SD 2.3; 12 females, 8 males; test-ear PTA4 mean 6.4 dB HL, SD 4.4; Shen and Neely, 2026) completed one unpracticed 100-trial qCLS run across pure tones and four 100%-modulated, root-mean-square (RMS)-normalized SAM conditions (1/4-octave and 1-octave SAM, defined by the spectral span between lower and upper modulation sidebands, alongside fixed-rate 20-Hz and 100-Hz SAM). Following Shen and Neely (2026), all modeling spanned the eight primary frequencies from 250 Hz to 4 kHz (250, 500, 750, 1000, 1500, 2000, 3000, and 4000 Hz), excluding 6 kHz where single-frequency ER-3A calibration delivered 1-octave noise +4.5 dB above nominal at one-quarter effective bandwidth (vs. < 0.5 dB below 3 kHz, −0.7 dB at 3 kHz, and −1.4 dB at 4 kHz; 250-Hz to 3-kHz check in Table S6a). Individual ELCs were evaluated at Soft (CU 12.5), Medium (CU 22.5), and Loud (CU 32.5) boundaries (72 target levels per BTNRH participant; 120 per UW participant). Measured bandwidth or modulation effects were defined as equally loud pure-tone level minus test-stimulus level (in dB), so negative values denote loudness depression and positive values denote loudness summation.

### 2.2 Peripheral auditory stage and individualized hearing-loss model

Modeled stimuli were generated at 32 kHz (500-ms duration, 100-ms raised-cosine ramps, preserving the 20%-onset, 60%-steady-state, and 20%-offset proportions of the 1-s behavioral stimuli) with a flat transfer response over 250 Hz to 4 kHz. Because the original single behavioral noise waveforms were not saved in the public BTNRH release, primary noise conditions averaged five newly generated frozen flat-spectrum noise tokens per condition; a direct sensitivity check using single 1.0-s noise tokens with 200-ms ramps verified negligible parameter shift (Sec. 3.1; Supplementary Table S6). Signals passed through a 60-channel fourth-order complex gammatone filterbank spaced uniformly in equivalent rectangular bandwidth (ERB) rate z from 100 Hz to 10 kHz (60 uniformly spaced channels yielding Δ*z* = 0.547 ERB; Glasberg and Moore, 1990), with Hilbert envelopes e_k_(t) extracted over the steady-state window (0.12 to 0.38 s). For each participant i, threshold shift relative to the BTNRH NH mean audiogram, Δ*T*_i_(f_k_) = thr_i_(f_k_) - thr_NH_(f_k_), was interpolated linearly in log-frequency across channels. Raw channel envelope level was calculated as L_raw,k_(t) = 20 log_10_[max(G(f_k_) e_k_(t) 10^L/20^, 10^-12^)] (capped at 150 dB SPL), where G(f_k_) is a smooth cubic outer- and middle-ear transfer polynomial (Supplementary Table S1). Each channel’s raw level was then mapped to an individualized effective channel level L_eff,k_(t) via a two-component recruiting hearing-loss model,

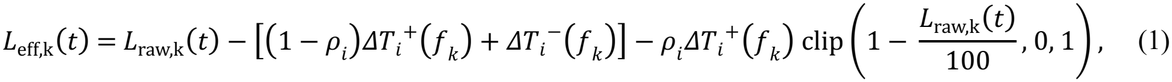

where Δ*T*_i_^+^(f_k_) = max(Δ*T*_i_(f_k_), 0) and Δ*T*_i_^-^(f_k_) = min(Δ*T*_i_(f_k_), 0) denote positive and negative threshold shifts relative to the NH reference, *ρ*_i_ in [0, 1] is the individual peripheral recruiting fraction (fixed at 0 with Δ*T*_i_ = 0 for UW NH participants), and clip(x, 0, 1) constrains its argument to the unit interval. Intuitively, Eq. (1) phenomenologically partitions elevated thresholds into a level-independent non-recruiting attenuation component and a level-dependent recruiting component that is maximal near threshold and vanishes linearly at 100 dB SPL (Moore and Glasberg, 2004; Neely et al., 2026). Each channel’s effective envelope level then passed through the instantaneous sample-by-sample quadratic compression and nonlinear rate stage of Neely and Jesteadt (2005) and Shen and Neely (2026),

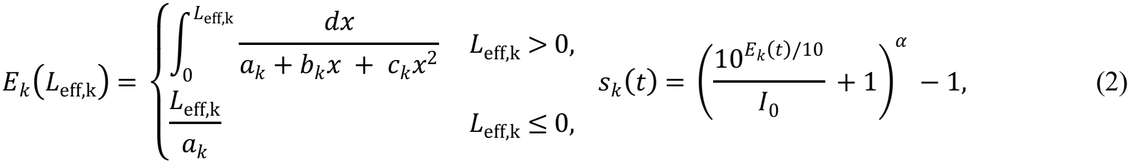

where E_k_(t) = E_k_(L_eff,k_(t)) is the instantaneous compressed excitation level, x is a dummy integration variable, a_k_, b_k_, and c_k_ are linear functions of log-frequency u = log_10_(f_k_ / 1000 Hz), I_0_ is the intensity knee, *α* is the compressive rate exponent, and steady-state channel activity s̅_k_ = <s_k_(t)>_t_ drives the central integration stage. Intuitively, pointwise compression accounts simultaneously for pure-tone loudness growth and within-channel envelope-fluctuation depression. Each central model used its own fixed 13-parameter pure-tone periphery calibrated to BTNRH NH group pure-tone growth across 250 Hz to 4 kHz using 1-dB log-loudness level inversion because pure tones excite multiple adjacent auditory filters, causing the central integration stage to affect pure-tone loudness growth unless peripheral scaling and compression are calibrated jointly (divisive normalization used the normative periphery of Shen and Neely, 2026, while NEA and classical linear summation used refitted matched pure-tone peripheries; Supplementary Table S1; group pure-tone root-mean-square error [RMSE]: 1.14 dB for NEA, 1.33 dB for classical linear summation, and 1.84 dB for divisive normalization). All 67 HI participants and all 20 UW NH participants were strictly separate from this NH pure-tone calibration set; for the 31 BTNRH NH participants, a 5-fold cross-validated periphery calibration check verified that shared group calibration did not bias individual estimates (Sec. 3.1; Table S6). Modeled loudness N (sones) mapped to ISO 16832:2006 CU via log-linear interpolation of the normative CU-to-sone lookup table (Rasetshwane et al., 2015; Neely et al., 2026; Table S1), giving targets of 0.649 (CU 12.5), 6.76 (CU 22.5), and 22.58 sones (CU 32.5).

### 2.3 Candidate central loudness integration models

Three phenomenological central integration models were compared at the individual level, yielding model-derived behavioral indices of suppression rather than direct physiological measurements. First, classical linear summation integrates channel activity linearly across ERB rate, N = C 10^gc,i^ Δ*z* ∑_k_ s̅_k_, where C is the normative scale constant and g_c,i_ is an individual scalar central gain offset in log_10_-sone units (reported in dB equivalent as 30 g_c,i_, reflecting the approximate 10-dB doubling rule for sones under a 0.3 power-law loudness exponent). Second, global NEA (Neely et al., 2026) blends summed and peak channel activity through a listener-specific weight w_i_,

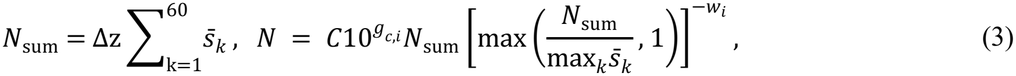

where N_sum_ is summed specific loudness, max_k_ s̅_k_ is peak channel activity, and w_i_ in [0.0, 1.3] controls across-channel suppression (matched-periphery NH CLS reference w_0_ = 0.665, refitted jointly with NEA’s matched pure-tone periphery, vs. w_0_ = 0.636 on the shared periphery of Shen and Neely, 2026; shared-periphery Leibold et al., 2007 reference w = 0.39). Intuitively, *W*_∞_ = N_sum_ / max_k_ s̅_k_ measures effective excitation bandwidth in ERB units, so Eq. (3) applies a spatially uniform per-channel suppression weight *ω*_k_ = *W*_∞_^-wi^ across all channels. Setting w_i_ = 0 recovers classical linear summation (*ω*_k_ = 1), w_i_ = 1 tracks peak channel activity alone, values between 0 and 1 progressively suppress broadband loudness, and values above 1 represent super-inhibitory suppression where off-frequency excitation reduces total loudness below the peak channel alone.

Third, local divisive normalization (Carandini and Heeger, 2012; Shen and Neely, 2026) applies finite-span shunting inhibition over a Gaussian ERB neighborhood controlled by an individual exponent p_i_,

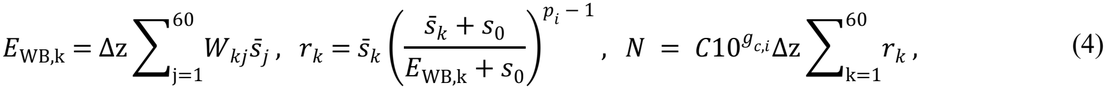

where W_kj_ = exp(−0.5[(z_k_ −z_j_) / *σ*_ERB_]^2^) defines a Gaussian inhibitory kernel fixed at its group-fitted NH width (*σ*_ERB_ = 3.40 ERBs), s_0_ = 4.06 is the normative semi-saturation constant (with s̅_k_ and E_WB,k_ floored at 10^-12^), and p_i_ in [1.0, 3.2] is the individual normalization exponent (normative NH CLS reference p_0_ = 2.129; Leibold et al., 2007 reference p = 1.95; Shen and Neely, 2026). Intuitively, s_0_ preserves linear summation near threshold, whereas at supra-threshold levels Eq. (4) applies a channel-specific local weight *ω*_k_ = [(s̅_k_ + s_0_) / (E_WB,k_ + s_0_)]^pi-1^ that preserves activity near excitation peaks while preferentially suppressing off-frequency skirts; setting p_i_ = 1 yields classical summation and p_i_ = 2 yields canonical quadratic divisive normalization within the finite inhibitory span while allowing positive summation to recover above roughly 1.5 octaves. Figure 1 illustrates how these three central integration models weight channels across frequency (left panel) and predict loudness bandwidth effects across 0.05 to 3 octaves at representative NH and moderate HI median suppression values (right panel).

**Figure 1.**
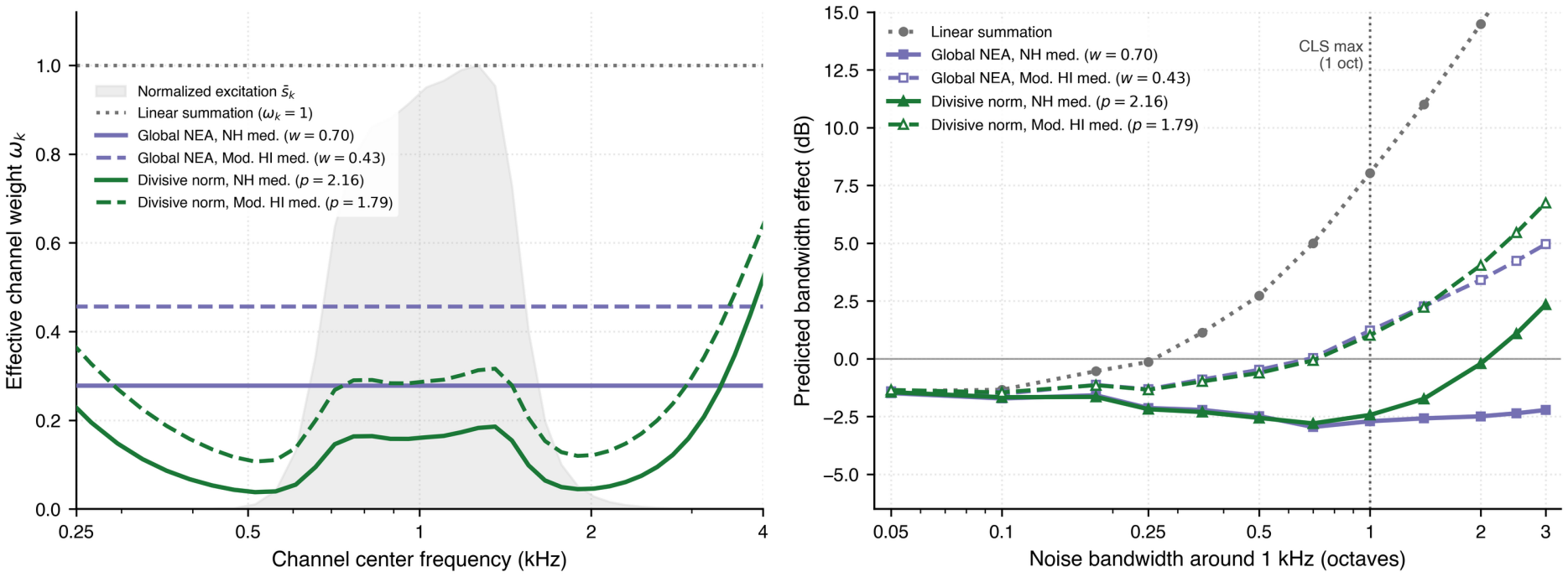
Mechanistic comparison of classical linear summation, global neural-ensemble averaging (NEA), and local divisive normalization at representative normal-hearing (NH) and moderate hearing-impaired (HI) median suppression parameters (Table 1). Left and right panels show the effective per-channel suppression weight *ω*_k_ applied to steady-state channel activity s̅_k_ for a 1-kHz, 60-dB-SPL 1-octave noise across channel center frequency and the resulting predicted bandwidth loudness effect (equally loud pure-tone level minus noise level) across noise bandwidths from 0.05 to 3 octaves around 1 kHz. Gray dotted lines denote classical linear summation (*ω*_k_ = 1), purple lines and squares denote global NEA (solid: NH median w = 0.70; dashed: moderate HI median w = 0.43), green lines and triangles denote local divisive normalization (solid: NH median p = 2.16; dashed: moderate HI median p = 1.79), and the gray shaded profile in the left panel shows the normalized peripheral excitation pattern s̅_k_. The vertical dotted line in the right panel marks the 1-octave maximum bandwidth of the CLS datasets, illustrating tight NEA and divisive-normalization equivalence up to 1 octave and divergence above 1.5 octaves.

**Table 1.** Audiometric thresholds, measured 1-octave bandwidth effects at medium loudness (CU 22.5), recovered individual-level model parameters (Mean (SD) / Median where shown), and fitted bandwidth RMSEs across independent BTNRH (N = 98) and UW SAM (N = 20) participants (one monaural test ear per participant; 250 Hz to 4 kHz).

| **Cohort** | **n** | **PTA4 (dB HL)** | **1-oct effect (dB)** | **NEA w (Mean (SD) / Med)** | **DivNorm p (Mean (SD) / Med)** | **NEA *ρ*** | **Linear sum RMSE (dB)** | **NEA RMSE (dB)** | **DivNorm RMSE (dB)** |
|---|---|---|---|---|---|---|---|---|---|
| BTNRH NH | 31 | 8.7 (4.7) | −2.6 (5.9) | 0.71 (0.37) / 0.70 | 2.23 (0.53) / 2.16 | 0.77 (0.24)* | 9.15 | 5.23 | 5.15 |
| BTNRH Milder HI | 30 | 20.8 (4.8) | +0.7 (5.3) | 0.50 (0.27) / 0.53 | 1.96 (0.34) / 1.99 | 0.77 (0.30) | 7.38 | 4.62 | 4.66 |
| BTNRH Moderate HI | 37 | 40.1 (10.8) | +1.0 (5.1) | 0.43 (0.32) / 0.43 | 1.75 (0.47) / 1.79 | 0.64 (0.24) | 6.98 | 4.50 | 4.50 |
| BTNRH All | 98 | 24.2 (15.3) | −0.2 (5.6) | 0.54 (0.34) / 0.56 | 1.97 (0.49) / 1.97 | 0.72 (0.26) | 7.79 | 4.76 | 4.75 |
| UW SAM NH† | 20 | 6.4 (4.4) | +1.4 (5.1)† | 0.81 (0.35) / 0.88 | 2.37 (0.51) / 2.39 | 0.00 (fixed) | 7.88† | 6.66† | 6.87† |

*Note.* Every n counts unique participants (one test ear each). DivNorm = local divisive normalization; NEA = global neural-ensemble averaging. \*In BTNRH NH participants, positive threshold shifts relative to the NH mean audiogram were small (mean maximum 6.6 dB), so weakly constrained *ρ*<sub>i</sub> drifted above the 0.50 prior; fixing *ρ*<sub>i</sub> = 0 in NH yielded virtually identical w<sub>i</sub> (*ρ*<sub>s</sub> = 0.993) and p<sub>i</sub> (*ρ*<sub>s</sub> = 0.997). †UW SAM NH values reflect 1-octave SAM (column 4) and fitted condition RMSE across all four SAM conditions (columns 8 to 10); resolved 1-octave SAM tones undergo less within-channel depression than flat-spectrum noise, so positive 1-octave SAM summation (+1.4 dB) coexists with strong across-channel suppression (w = 0.81; Shen and Neely, 2026).

### 2.4 Individual parameter fitting, cross-run validation, and sensitivity analyses

For primary BTNRH individual modeling, each participant’s ELCs were averaged across available runs (two runs for n = 92 participants; one run for n = 6 participants). Three parameters were estimated per participant under NEA (*ρ*_i_, g_c,i_, w_i_) and divisive normalization (*ρ*_i_, g_c,i_, p_i_), and two under classical linear summation (*ρ*_i_, g_c,i_), by minimizing a weighted log_10_-sone mean-squared error objective via bounded numerical optimization (L-BFGS-B). The BTNRH objective combined pure-tone error (weight 1.0) with relative bandwidth errors for 1/4-octave (weight 2.0) and 1-octave noise (weight 3.0), plus weak quadratic regularization (*λ* = 0.002 toward priors *ρ*_0_ = 0.50 and w_0_ = 0.665 or p_0_ = 2.129). For UW NH participants, *ρ*_i_ was fixed at 0 and parameters were fitted across pure tones (weight 1.0) and the four SAM conditions (weight 2.0). Parameter bounds were *ρ*_i_ in [0.0, 1.0], g_c,i_ in [-1.2, 1.2] log_10_-sone units, w_i_ in [0.0, 1.3], and p_i_ in [1.0, 3.2].

Because optimization operated in log_10_-sone space, fitted parameters and qVCV regressions were invariant to level inversion; post-hoc dB RMSEs used a listener-specific 1-dB log-loudness pure-tone lookup grid (−10 to 120 dB SPL, matching Shen and Neely, 2026; verified against 1-dB cubic interpolation in Table S6a) for fitted contours and bidirectional cross-run validation across the n = 92 retest participants (mean of Run-1-fitted parameters evaluated on Run 2 and vice versa without refitting). To separate the benefit of incorporating across-channel suppression from the effect of single-run listener individualization, we evaluated three fixed-suppression cross-run baselines using the same bounded optimization of *ρ*_i_ and g_c,i_: fixed normative NH suppression (w_0_ = 0.665 or p_0_ = 2.129), leave-one-out cohort-mean suppression, and leave-one-out hearing-loss tier-mean suppression (NH, milder HI, moderate HI). To contextualize cross-run model errors, we also computed the raw Run 1 versus Run 2 behavioral discrepancy RMSE directly from the measured ELCs. Note that this raw discrepancy measures the difference between two noisy behavioral observations (expected root-mean-square √2 *σ*_obs_ under independent run noise of standard deviation *σ*_obs_), whereas cross-run model RMSE compares a three-parameter model fitted on Run 1 against noisy Run 2 data. Because fitting a smooth three-parameter model attenuates Run-1 observation variance, cross-run model error can fall below the raw Run 1 to Run 2 discrepancy while remaining above single-run observation noise (*σ*_obs_); thus, the raw discrepancy serves as a descriptive behavioral reference rather than a strict lower bound. Group comparisons used Mann-Whitney U tests, Wilcoxon signed-rank tests, Spearman rank correlations (*ρ*_s_), and multivariable ordinary least squares (OLS) regressions adjusting simultaneously for PTA4 and age. Complete reliability diagnostics (Sec. S2), UW SAM replication (Sec. S3), and sensitivity analyses (Sec. S5) appear in the Supplementary Material.

### 2.5 Evaluation against aided and unaided qVCV consonant identification

Recovered BTNRH loudness profiles were paired with qVCV consonant-in-noise identification records from the same HI participants (n = 64 unaided, n = 39 laboratory-fit aided, and n = 26 nested personal-aid; Neely, 2026; Hajicek et al., 2026). In qVCV, ten consonants (/b, d, g, t, k, v, z, s, sh, n/; two tokens each) in /a/ context were presented at 65 dB SPL RMS in speech-shaped noise at consonant-specific signal-to-noise ratios (SNRs; 0 to +15 dB) monaurally via circumaural headphones (Sennheiser HD 280 Pro, placed over the hearing aid during aided testing) in a 100-trial closed-set task (five repetitions per token across 20 tokens) using a 14-alternative consonant response grid that included 4 unpresented foils. Unaided scores averaged up to four blocks (4-run Cronbach’s *α* = 0.904; Run 1 to Run 2 r = 0.705 across n = 63 participants with four valid runs), whereas aided conditions used single 100-trial blocks with either a commercial WDRC hearing aid fitted to NAL-NL2 targets and verified on an Audioscan Verifit 2 or participants’ own aids. Available 65-dB SPL Verifit real-ear records (aided Speech Intelligibility Index [SII] and 0.5- to 4-kHz deviation from NAL-NL2 targets) were analyzed for n = 18 laboratory-fit and n = 12 personal-aid participants.

Following Hajicek et al. (2026), the primary qVCV outcome was predicted pure-tone average (pPTA, in dB HL equivalents; lower values denote better consonant identification), derived via principal component analysis (PCA) and regularized logistic regression (*λ* = 3) of consonant confusion matrices onto PTA(1, 2, 4 kHz). Because pPTA expresses consonant confusion accuracy on an audiometric dB HL scale using weights originally developed on the overarching BTNRH cohort, all aided models controlled directly for each participant’s unaided pPTA, and we evaluated rationalized arcsine units (RAU; Studebaker, 1985; computed per 100-trial block) and quasibinomial logistic generalized linear models (GLMs) on raw 100-trial recognition proportions in parallel as weight-free secondary accuracy checks. Four clear data-entry errors in the public qVCV spreadsheet (three impossible Run-3 unaided percent-correct entries exceeding 100% and one out-of-range Run-2 unaided pPTA entry of 115 dB HL in an unaided-only participant; detailed in Supplementary Sec. S4) were excluded prior to averaging each participant’s remaining valid unaided blocks.

We distinguished a primary 18-test hypothesis family from exploratory secondary checks. The primary 18-test family comprised 18 nested OLS regressions predicting continuous pPTA (Supplementary Table S4), evaluating incremental variance explained (Δ*R*^2^, partial F test) and exact leave-one-out cross-validation (LOOCV) RMSE change when adding individual model parameters (w_i_, *ρ*_i_, g_c,i_ under NEA; p_i_ and *ρ*_i_ under divisive normalization) or model-free observed bandwidth summaries to clinical baselines (PTA4 + age + unaided pPTA for aided outcomes; PTA4 + age for unaided outcomes), alongside pure-tone dynamic-range controls (DR_PT_, defined as mean pure-tone level at CU 42.5 minus CU 7.5 across 250 Hz to 4 kHz). Two model-free observed comparators were tested: mean 1-octave summation at medium loudness (d_1,med_, 8 observations per participant) and a matched 48-observation bandwidth average across both noise bandwidths and all three fitted categories (d_obs,48_). Benjamini-Hochberg false discovery rate (FDR) adjustment (q_BH_) was applied across all 18 primary tests. Prediction-gain uncertainty was quantified via 10,000-resample paired LOOCV-error bootstraps alongside repeated 5-fold cross-validation and bootstrap refitting (reported in full in Supplementary Sec. S4). Exploratory secondary checks (Tables S5 and S6) examined RAU OLS accuracy, quasibinomial logistic GLMs (accounting for between-listener overdispersion relative to 100-trial binomial variance via Pearson dispersion phi), Verifit real-ear subsets, Run-1-only w_i_, single-block Run-1 unaided pPTA, matched unaided subsets, PTA(1, 2, 4 kHz), 4- to 8-kHz, 6- to 8-kHz, and speech-weighted threshold controls, and outlier or floor exclusions.

## 3. Results

### 3.1 Hearing-loss dose-response, individual fit accuracy, and sensitivity analyses

Figure 2 shows recovered across-channel suppression across all 98 BTNRH participants for global NEA (top row, w_i_) and local divisive normalization (bottom row, p_i_), and Table 1 summarizes cohort distributions across BTNRH and UW cohorts. In the measured contours, mean 1-octave bandwidth effects at CU 22.5 shifted from loudness depression in NH participants (−2.6 dB) to positive summation in milder HI (+0.7 dB) and moderate HI (+1.0 dB) participants. Correspondingly, modeled suppression declined with hearing loss under both global NEA (NH vs. all HI mean w_i_ = 0.71 vs. 0.46; Mann-Whitney U = 1461.5, p = 0.0012) and local divisive normalization (p_i_ = 2.23 vs. 1.84; U = 1530.5, p = 0.0002). Across all 98 participants, suppression correlated negatively with PTA4 (NEA *ρ*_s_ = −0.395, p = 5.58 × 10^-5^; divisive normalization *ρ*_s_ = −0.503, p = 1.31 × 10^-7^) while retaining wide within-tier heterogeneity (moderate HI w_i_ interquartile range 0.15 to 0.61). As expected from internal parameter recovery on the same CLS contours, recovered suppression tracked measured 1-octave effects tightly (NEA *ρ*_s_ = −0.907; divisive normalization *ρ*_s_ = −0.897). Adjusting simultaneously for PTA4 and age (variance inflation factor [VIF] = 1.75) confirmed that PTA4 remained negatively associated with suppression beyond the 24-year NH-to-HI age gap for both NEA w_i_ (PTA4 *β*_std_ = −0.264, p = 0.034; age p = 0.105) and divisive-normalization p_i_ (PTA4 *β*_std_ = −0.320, p = 0.0074; age p = 0.045). Boundary-uncensored checks and strict PTA4 > 20 dB HL reclassification preserved or strengthened these slopes, whereas excluding the single severe-loss CLS-only participant (PTA4 = 81.2 dB HL) preserved divisive normalization (p = 0.013) and attenuated age-adjusted NEA w_i_ to p = 0.072 (Supplementary Table S6a).

**Figure 2.**
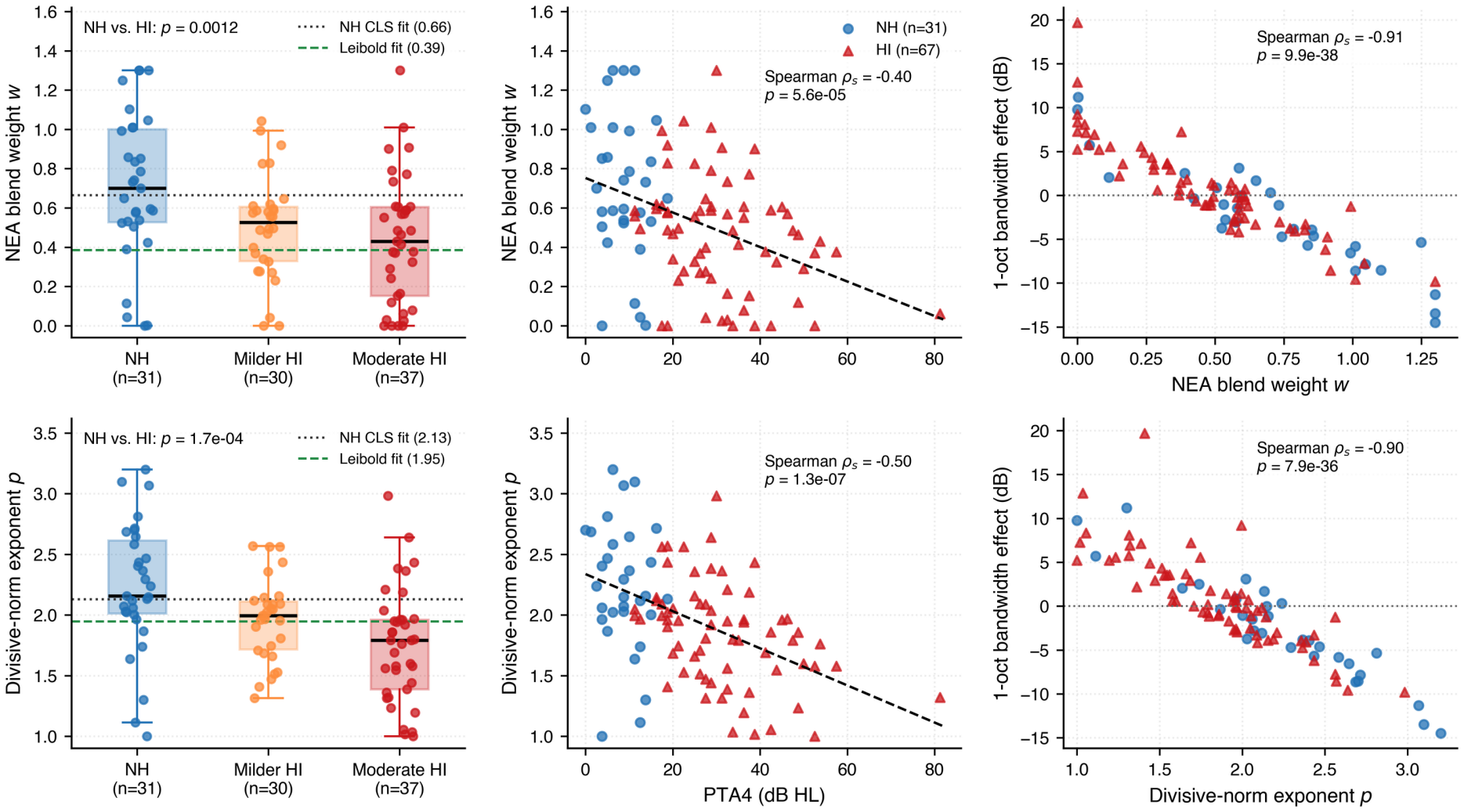
Hearing-loss dose-response of individual across-channel loudness suppression parameters across 98 BTNRH participants (one monaural test ear per participant; 250 Hz to 4 kHz). Top and bottom rows show global neural-ensemble averaging (NEA) blend weights w and local divisive-normalization exponents p, respectively; left, middle, and right columns display group distributions across normal-hearing (NH), milder hearing-impaired (HI), and moderate HI tiers, relationships with four-frequency pure-tone average (PTA4), and relationships with measured 1-octave bandwidth effects at CU 22.5. Blue circles denote NH participants, red triangles denote HI participants, orange circles in the left panels denote milder HI participants, horizontal dotted lines mark group NH CLS reference fits (w = 0.665; p = 2.13), dashed green lines mark companion group fits to Leibold et al. (2007) (w = 0.39; p = 1.95; Shen and Neely, 2026), and dashed black lines indicate linear regression trends. Box plots show medians (thick black bars), interquartile ranges (shaded boxes), and 1.5x interquartile whiskers.

Figure 3 and Table 2 compare fitted and cross-run validation accuracy (n = 92 retest participants) alongside cross-model correspondence. Across all 98 BTNRH participants, both suppression models reduced fitted bandwidth RMSE by 3.03 to 3.04 dB relative to classical linear summation (7.79 to 4.76 and 4.75 dB; p < 0.0001). In cross-run validation (left and middle panels of Fig. 3), bandwidth RMSE dropped from 8.61 dB (linear summation) to 6.83 dB under NEA and 6.80 dB under divisive normalization (both p < 0.0001 vs. linear summation), demonstrating virtually identical cross-run accuracy across the two suppression formulations (unrounded mean difference 0.04 dB, p = 0.270). Descriptively, both cross-run model errors lay slightly below the raw Run 1 versus Run 2 behavioral discrepancy (7.26 dB, SD 3.40; dashed line in Fig. 3) and above the implied single-run observation noise (7.26 / √2 = 5.14 dB), whereas linear summation (8.61 dB) remained well above the raw discrepancy (with NH and HI cross-run RMSEs of 7.18 vs. 6.68 dB under NEA and 7.21 vs. 6.62 dB under divisive normalization). Crucially, however, single-run individualized fits (6.83 and 6.80 dB) did not outperform fixed normative NH suppression (6.78 and 6.76 dB; p = 0.870 and 0.919), leave-one-out cohort-mean suppression (6.70 and 6.72 dB; p = 0.230 and 0.523), or leave-one-out tier-fixed suppression (6.65 and 6.63 dB; p = 0.286 and 0.257; Table 2), demonstrating that single-run cross-run loudness gains stemmed from including across-channel suppression rather than single-run parameter individualization. Pure-tone RMSEs remained higher (9.62 to 10.17 dB cross-run vs. 6.18 dB raw Run 1 to Run 2 discrepancy; implied single-run noise 4.37 dB) due to frequency-specific curvature beyond two global parameters. Recovered w_i_ and p_i_ converged tightly across participants (right panel of Fig. 3; *ρ*_s_ = 0.957), indicating that both formulations indexed largely the same behavioral suppression dimension.

**Figure 3.**
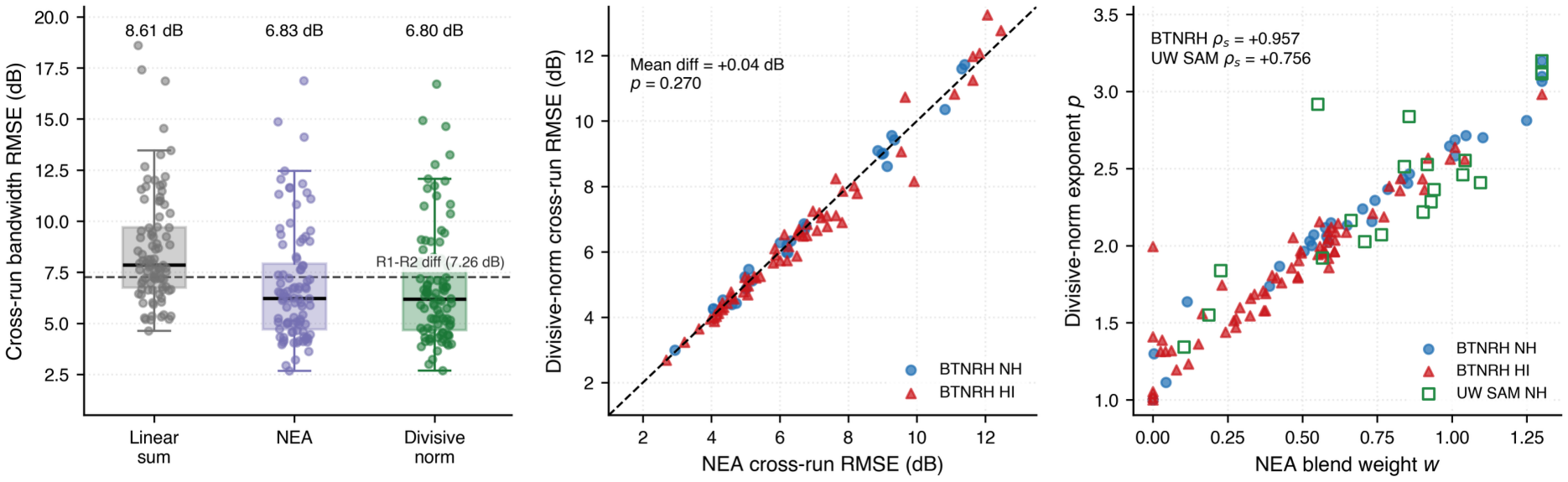
Individual-level cross-run prediction accuracy and cross-model parameter equivalence. Left, middle, and right panels show cross-run bandwidth RMSE distributions across linear summation, global NEA, and local divisive normalization (n = 92 BTNRH retest participants; dashed horizontal line marks the 7.26-dB raw Run 1 versus Run 2 behavioral discrepancy), paired per-participant cross-run RMSEs for divisive normalization versus NEA (BTNRH retest cohort only), and the close correspondence between individual NEA blend weights w and divisive-normalization exponents p across all BTNRH and UW participants. Gray, purple, and green symbols in the left panel denote linear summation, NEA, and divisive normalization; blue circles and red triangles denote BTNRH NH and BTNRH HI participants in the middle and right panels; open green squares denote UW SAM NH participants in the right panel only; and the dashed diagonal in the middle panel marks equality. Box plots show medians, interquartile ranges, and 1.5x interquartile whiskers, with group mean RMSEs printed above each distribution.

**Table 2.** Individual-level fitted and cross-run validation RMSEs (dB) comparing classical linear summation, global NEA, and local divisive normalization across independent BTNRH and UW SAM participants.

| **Evaluation metric** | **n** | **Linear sum** | **Global NEA** | **Divisive norm** | **NEA vs. DivNorm Wilcoxon p** |
|---|---|---|---|---|---|
| BTNRH raw Run 1 vs. Run 2 behavioral bandwidth discrepancy (dB) | 92 | 7.26* | 7.26* | 7.26* | n/a |
| BTNRH raw Run 1 vs. Run 2 behavioral pure-tone discrepancy (dB) | 92 | 6.18* | 6.18* | 6.18* | n/a |
| BTNRH fitted bandwidth RMSE (dB) | 98 | 7.79 | 4.76 | 4.75 | 0.441 |
| BTNRH fitted pure-tone RMSE (dB) | 98 | 8.81 | 8.28 | 7.81 | <0.001 |
| BTNRH cross-run validation bandwidth RMSE, individualized (dB) | 92 | 8.61 | 6.83 | 6.80 | 0.270 |
| BTNRH cross-run bandwidth RMSE, fixed NH group (*w*<sub>0</sub> / *p*<sub>0</sub>) (dB)† | 92 | n/a | 6.78 | 6.76 | n/a |
| BTNRH cross-run bandwidth RMSE, leave-one-out tier-fixed (dB)† | 92 | n/a | 6.65 | 6.63 | n/a |
| BTNRH cross-run validation pure-tone RMSE (dB) | 92 | 10.17 | 9.75 | 9.62 | 0.105 |
| UW SAM fitted condition RMSE, all participants (dB) | 20 | 7.88 | 6.66 | 6.87 | 0.0064 |
| UW SAM fitted condition RMSE, excl. high-variance outlier (dB) | 19 | 7.09 | 5.88 | 6.06 | 0.012 |

*Note.* \*Model-independent descriptive reference (repeated across columns) computed directly as the root-mean-square difference between measured Run 1 and Run 2 ELCs over 250 Hz to 4 kHz and CU 12.5, 22.5, and 32.5 (bandwidth SD = 3.40 dB, median 6.27 dB, implied single-run observation noise 7.26 / √2 = 5.14 dB; pure-tone SD = 3.32 dB, median 5.69 dB, implied single-run noise 4.37 dB). †Fixed-suppression cross-run baselines optimized only *ρ*<sub>i</sub> and g<sub>c,i</sub> on each training run (with leave-one-out cohort-mean and tier-mean suppression constants averaged strictly over the remaining N - 1 participants); single-run individualized RMSEs (6.83 and 6.80 dB) did not differ significantly from fixed NH group (mean differences +0.05 dB, p = 0.870 for NEA; +0.04 dB, p = 0.919 for divisive normalization), leave-one-out cohort-mean (6.70 and 6.72 dB; +0.13 dB, p = 0.230 and +0.08 dB, p = 0.523), or leave-one-out tier-fixed suppression (+0.18 dB, p = 0.286 and +0.17 dB, p = 0.257). UW SAM rows reflect fitted errors on an independent cohort rather than cross-run validation.

Cross-cohort, reliability, and modeling sensitivity analyses are detailed in Supplementary Secs. S2, S3, and S5 (Tables S2 and S6; Figs. S1 and S2). First, in the independent UW SAM-tone NH cross-site fit check (N = 20), recovered suppression did not differ significantly from BTNRH NH values (p ≥ 0.224) and replicated the condition-fit improvement over linear summation (Table 2; NEA 6.66 dB and divisive normalization 6.87 dB vs. linear summation 7.88 dB; NEA vs. divisive normalization p = 0.0064, or p = 0.012 excluding one high-variance UW participant). Second, single-run reliability from separate BTNRH CLS runs was poor for suppression under both models (NEA w_i_ two-way absolute-agreement intraclass correlation coefficient [ICC(A,1)] = 0.386 [95% CI: 0.175, 0.558], 1-run standard error of measurement [SEM] = 0.274; divisive-normalization p_i_ ICC(A,1) = 0.357 [0.152, 0.529], SEM = 0.414; Koo and Li, 2016; subgroup HI ICCs 0.316 and 0.277; observed bandwidth ICC(A,1) = 0.453 for d_1,med_ and 0.505 for d_obs,48_; Table S2a), explaining why single-run fits did not outperform fixed-group suppression and motivating the two-run averaging used for the primary qVCV predictor. Bandwidth-stratified retest checks (Table S2b) confirmed robust single-run errors of 3.6 to 4.4 dB at Soft and Medium loudness, lower noise-band than tone error at Loud ratings in HI (p ≤ 0.017), and unchanged ICC without > 20-dB outlier runs. Third, suppression rank ordering was highly robust across all perturbation checks (Table S6a): 5-fold cross-validated NH periphery calibration (n = 31 NH; *ρ*_s_ = 0.979 for w_i_, 0.960 for p_i_), refitting with single 1.0-s noise tokens and 200-ms ramps (N = 98; mean w_i_ 0.539 to 0.537, *ρ*_s_ = 0.9985), equal-weight (1, 1, 1) optimization (*ρ*_s_ ≥ 0.983), fixing NH *ρ*_i_ = 0 (*ρ*_s_ ≥ 0.993), excluding the 8-kHz-flagged HI ear (n = 97), 250-Hz to 3-kHz refits (*ρ*_s_ ≥ 0.967), 1-dB shape-preserving cubic (PCHIP) inversion (RMSE shift ≤ 0.01 dB), and broadened HI gammatone filters (1.5x and 2.0x ERB; NEA NH-vs.-HI p ≤ 0.0002, *ρ*_s_ ≥ 0.959, whereas fixed-kernel divisive normalization attenuated at 2.0x ERB, p = 0.310). To summarize, including across-channel suppression consistently improves cross-run bandwidth prediction over linear summation and declines with hearing loss alongside wide variation unexplained by PTA4, though poor single-run CLS precision prevents single-run individualization from outperforming fixed group- or tier-level suppression.

### 3.2 Prediction of aided versus unaided qVCV consonant identification

Figure 4 summarizes model evaluation against BTNRH qVCV consonant-in-noise identification across laboratory-fit aided (n = 39 HI), nested personal-aid (n = 26 HI), and unaided (n = 64 HI) participants (complete tables appear in Supplementary Tables S3 to S5). Univariately (left panel of Fig. 4; Table S3), both suppression parameters correlated inversely with aided pPTA and positively with aided RAU accuracy with laboratory-fit aids (NEA w_i_: pPTA *ρ*_s_ = −0.592, RAU *ρ*_s_ = +0.533; divisive-normalization p_i_: pPTA *ρ*_s_ = −0.581, RAU *ρ*_s_ = +0.527; all p < 0.001) and with nested personal aids (NEA w_i_: pPTA *ρ*_s_ = −0.516, p = 0.0070, RAU *ρ*_s_ = +0.626, p < 0.001; divisive-normalization p_i_: pPTA *ρ*_s_ = −0.517, p = 0.0069, RAU *ρ*_s_ = +0.633, p < 0.001), tracking one another closely while matching or exceeding PTA4, age, and observed bandwidth summaries.

**Figure 4.**
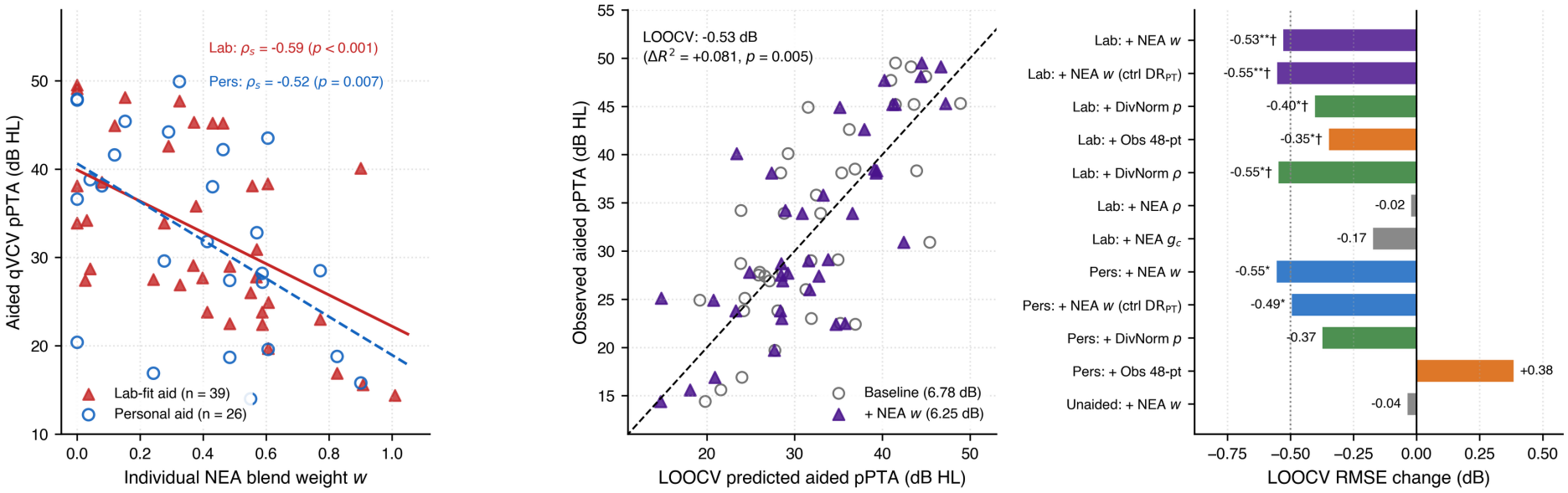
Behavioral evaluation of individual loudness-model parameters against BTNRH qVCV consonant-in-noise identification. Left, middle, and right panels show aided qVCV predicted pure-tone average (pPTA) versus individual NEA blend weight w across laboratory-fit (n = 39 HI) and nested personal-aid (n = 26 HI) participants, observed versus leave-one-out cross-validated (LOOCV) predicted laboratory-fit aided pPTA for the clinical baseline (PTA4 + age + unaided pPTA) versus baseline + NEA w, and incremental LOOCV RMSE changes across parameters, matched 48-observation bandwidth average (Obs 48-pt), pure-tone dynamic-range controls (DR_PT_), and the unaided HI control (PTA4 + age, n = 64 participants). In the left panel, crimson triangles with solid line and open blue circles with dashed line denote laboratory-fit and nested personal-aid conditions; in the middle panel, open gray circles and filled purple triangles denote baseline and + NEA w predictions relative to the dashed identity diagonal; in the right panel, purple, blue, green, orange, and gray bars denote laboratory NEA, personal-aid NEA, divisive normalization, matched observed 48-point average, and non-suppression or unaided comparators. Asterisks denote unadjusted partial F-test significance (* p < 0.05, ** p < 0.01), daggers denote Benjamini-Hochberg FDR significance (*q*_BH_ < 0.05 across all 18 primary qVCV tests; Supplementary Table S4), and the vertical dotted line marks a 0.50-dB LOOCV improvement reference.

Within the primary 18-test FDR family (middle and right panels of Fig. 4; Table S4; single-predictor max VIF ≤ 2.20), nested OLS and exact LOOCV revealed distinct association patterns across aided and unaided listening. Beyond the clinical baseline (PTA4 + age + unaided pPTA) with laboratory-fit aids (n = 39), adding NEA w_i_ achieved FDR significance (*R*^2^ 0.616 to 0.698, Δ*R*^2^ = +0.081, F = 9.13, p = 0.0048, q_BH_ = 0.044; *β*_std_ = −0.316, *β* = −10.16 dB [95% CI: −17.00, −3.33]) and reduced LOOCV RMSE by −0.53 dB (6.78 to 6.25 dB). Divisive-normalization p_i_ (−0.40 dB, q_BH_ = 0.044), raw d_1,med_ (−0.39 dB, q_BH_ = 0.044), and matched d_obs,48_ (−0.35 dB, q_BH_ = 0.044) also achieved FDR significance with laboratory-fit aids. In the nested personal-aid subset (n = 26), adding NEA w_i_ to the clinical baseline yielded a comparable point estimate that was nominally significant but did not survive 18-test FDR correction (*R*^2^ 0.596 to 0.678, Δ*R*^2^ = +0.083, F = 5.39, p = 0.030, q_BH_ = 0.078; ΔLOOCV = −0.55 dB), with divisive-normalization p_i_ showing a parallel directional trend (−0.37 dB, p = 0.052, q_BH_ = 0.093; Table S4), whereas model-free observed bandwidth summaries worsened personal-aid error (+0.38 to +0.68 dB, p ≥ 0.188). Across both aided cohorts, resampling checks confirmed that although most cross-validation splits improved, 95% confidence intervals on LOOCV RMSE reductions were wide and spanned zero in these modest samples (paired-error bootstrap 95% CIs [-1.51, +0.58] dB with laboratory aids and [-1.99, +0.97] dB with personal aids; full repeated 5-fold cross-validation and bootstrap intervals appear in Supplementary Sec. S4).

In unaided HI consonant identification, no statistically significant association was observed beyond PTA4 and age across all 64 HI participants (NEA w_i_ Δ*R*^2^ = +0.021, p = 0.089, ΔLOOCV = −0.04 dB; divisive-normalization p_i_ p = 0.090; all loudness parameters p ≥ 0.089), remaining non-significant in the matched n = 39 laboratory-aid subset (p = 0.099), matched n = 26 personal-aid subset (p = 0.382), and single-block Run-1 unaided pPTA (p = 0.292; Table S6a). Direct paired slope contrasts across overlapping participants (aided minus unaided pPTA adjusted for PTA4 and age) showed directional but statistically non-significant aided-versus-unaided differences for NEA w_i_ both with laboratory-fit aids (n = 39; slope difference = −6.79 dB [95% CI: −14.42, +0.84], p = 0.079) and with personal aids (n = 26; −9.73 dB [-23.00, +3.53], p = 0.142). Paired residual comparisons showed that NEA w_i_ outperformed matched d_obs,48_ (−0.94 dB, bootstrap p = 0.034) with personal aids, with a paired Wilcoxon edge over d_obs,48_ with laboratory aids (p = 0.018; bootstrap p = 0.394). Consistent with their tight parameter convergence, global NEA w_i_ and local divisive-normalization p_i_ yielded closely aligned aided pPTA predictions in both cohorts (paired LOOCV differences of −0.13 dB with laboratory aids, bootstrap p = 0.264, and −0.18 dB with personal aids, bootstrap p = 0.157).

Parallel secondary analyses of Studebaker (1985) RAU accuracy (mean 70.3 RAU, SD 20.7 with laboratory aids; mean 71.5 RAU, SD 18.7 with personal aids; Table S5) and quasibinomial logistic GLMs on raw 100-trial recognition proportions showed the same divergent pattern across the two aided conditions. With nested personal aids, adding NEA w_i_ to the clinical baseline (PTA4 + age + unaided accuracy) significantly improved both RAU OLS prediction (*R*^2^ 0.644 to 0.730, Δ*R*^2^ = +0.086, F = 6.68, p = 0.017; ΔLOOCV = −1.39 RAU; closely matched by divisive-normalization p_i_ at ΔLOOCV = −1.41 RAU, p = 0.017, whereas d_obs,48_ did not reach significance, p = 0.090) and quasibinomial logistic GLM fit (dispersion *φ* = 4.95, log-odds *β* = +1.21 [95% CI: +0.30, +2.12], F = 7.91, p = 0.010, LOOCV RMSE 12.13% to 10.41% [-1.72%]; divisive-normalization p_i_ F = 7.63, p = 0.012, ΔLOOCV = −1.58%). With laboratory-fit aids, however, NEA w_i_ did not significantly improve aided RAU accuracy beyond the clinical baseline (baseline *R*^2^ = 0.411, Δ*R*^2^ = +0.007, p = 0.538, ΔLOOCV = +0.79 RAU) or quasibinomial logistic GLM fit (*φ* = 15.22, F = 0.25, p = 0.623, ΔLOOCV = +0.27%; divisive-normalization p_i_ p = 0.741), and unaided accuracy likewise showed no significant gain beyond PTA4 and age (n = 64, RAU p = 0.068; quasibinomial GLM *φ* = 37.50, F = 3.16, p = 0.080).

Comparing all three fitted parameters isolated across-channel suppression from peripheral recruitment (*ρ*_i_) and scalar central gain (g_c,i_) (right panel of Fig. 4; Table S4). Scalar central gain added no significant variance beyond the clinical baseline in either aided cohort (p ≥ 0.064), and peripheral recruiting fraction *ρ*_i_ did not generalize to personal aids (NEA *ρ*_i_ p = 0.602; Table S4). With laboratory-fit aids, divisive-normalization *ρ*_i_ reached FDR significance (ΔLOOCV = −0.55 dB, q_BH_ = 0.044; NEA *ρ*_i_ p = 0.233) before vanishing with personal aids. Entering all three NEA parameters jointly degraded laboratory-fit LOOCV (−0.14 vs. −0.53 dB) due to estimation noise in *ρ*_i_ and g_c,i_.

Control and sensitivity analyses verified that aided suppression gains were not explained by narrowband pure-tone dynamic range or analysis choices (Tables S4 to S6). Pure-tone dynamic range DR_PT_ (CU 42.5 minus CU 7.5) was orthogonal to NEA w_i_ (*ρ*_s_ = −0.06, p = 0.70), and adding w_i_ on top of the clinical baseline plus DR_PT_ preserved FDR-significant laboratory-fit gains (Δ*R*^2^ = +0.068, p = 0.0064, q_BH_ = 0.044; ΔLOOCV = −0.55 dB) and nominal personal-aid gains (Δ*R*^2^ = +0.075, p = 0.043, q_BH_ = 0.089; ΔLOOCV = −0.49 dB). Comparable aided gains persisted across three-frequency PTA(1, 2, 4 kHz), w_i_ = 0 floor exclusions, excluding the single aided participant with only one CLS run, equal objective weights, 1.0-s single-token noise refitting, and broadened HI filters (1.5x and 2.0x ERB), whereas adding test-ear 4- to 8-kHz or 6- to 8-kHz thresholds (n = 39 lab, n = 26 personal; HI *ρ*_s_ = −0.46 to −0.54) attenuated laboratory-fit NEA w_i_ (p = 0.108 to 0.112, ΔLOOCV = −0.02 to −0.04 dB; speech-weighted baseline p = 0.058) while retaining directional-to-nominal personal-aid gains (p = 0.036 to 0.058, −0.30 to −0.43 dB; RAU p = 0.041 to 0.100; Table S6b). Preliminary Verifit real-ear checks in small subsets with available records (n = 18 lab, mean target deviation −2.38 dB; n = 12 personal, −12.68 dB) showed no correlation between w_i_ and target deviation (p ≥ 0.371) and similar directional slopes (p = 0.053 to 0.060), though small residual degrees of freedom (df = 6 to 12; VIF = 2.74 to 4.95) preclude definitive inference.

Crucially, using Run-1-only w_i_ halved laboratory-fit LOOCV gain (−0.25 dB, p = 0.030) and rendered personal-aid pPTA (p = 0.201) and RAU (p = 0.058) non-significant. To summarize, two-run averaged across-channel suppression provides FDR-significant incremental prediction of laboratory-fit aided pPTA and supportive nominal gains with nested personal aids (corroborated on both RAU and quasibinomial logistic accuracy), tempered by attenuation when controlling for 4- to 8-kHz or 6- to 8-kHz thresholds with laboratory aids (p = 0.108 to 0.112), a null laboratory-fit accuracy check (RAU p = 0.538; quasibinomial GLM p = 0.623), wide cross-validated uncertainty intervals, and attenuated single-run stability.

## 4. Discussion

### 4.1 Convergence and equivalence of the two suppression formulations

Extending our companion group-level NH modeling study (Shen and Neely, 2026) to 118 independent participants demonstrated tight behavioral convergence between global NEA and local divisive normalization across stimuli up to 1 octave wide. Both formulations were retained in the current study because bandwidth data up to 1 octave cannot separate global from finite-span suppression; evaluating both established that the central findings hold across two distinct implementations of across-channel suppression. In the BTNRH cohort, both models reduced bandwidth RMSE by 3.03 to 3.04 dB in fitted contours and 1.78 to 1.81 dB in cross-run validation relative to linear summation with virtually identical cross-run accuracy (6.83 vs. 6.80 dB, p = 0.270), while small 0.2- to 0.47-dB fitted differences in Table 2 moved in opposite directions across BTNRH pure tones and UW SAM tones without affecting cross-run bandwidth generalization. Importantly, single-run individualized fits did not outperform fixed group- or tier-level suppression constants (6.63 to 6.78 dB) in cross-run loudness prediction, indicating that single-run CLS estimation variance offsets listener-specific loudness gains under the present protocol. Across both cohorts, the two formulations converged on highly consistent individual suppression rankings (BTNRH *ρ*_s_ = 0.957; UW *ρ*_s_ = 0.756), recovered the same hearing-loss dose-response, and yielded closely aligned aided qVCV predictions (paired LOOCV pPTA differences ≤ 0.18 dB, bootstrap p ≥ 0.157; personal-aid RAU gains of −1.39 vs. −1.41 RAU). As derived analytically in Supplementary Sec. S6, this convergence reflects an underlying functional equivalence: whenever peripheral excitation patterns lie inside the Gaussian inhibitory span (*σ*_ERB_ = 3.40 ERBs) and well above the semi-saturation constant s_0_ = 4.06, both Eq. (3) and Eq. (4) divide summed specific loudness by a power of an equivalent spectral width. Their predictions are expected to diverge primarily for multi-octave stimuli wider than 1.5 octaves (Leibold et al., 2007), where global NEA continues suppressing broadband loudness while finite-span divisive normalization allows positive summation to recover. Within the ≤ 1-octave regime evaluated here, both formulations provide equivalent behavioral descriptions: global NEA offers a compact one-parameter summary without fixed spatial-kernel or saturation constants, whereas local divisive normalization connects naturally to finite-span shunting inhibition (Winter and Palmer, 1995; Rabinowitz et al., 2011; Carandini and Heeger, 2012) when extending to wider broadband signals.

### 4.2 Interpreting aided consonant identification and prospective hypotheses

Both models recovered a progressive decline in across-channel suppression from NH to milder HI to moderate HI participants, mirroring the measured shift from 1-octave loudness depression in NH to positive summation in HI. Controls confirmed that this shift was not solely an artifact of peripheral compression loss, age confounding, or fixed NH filter widths: Eq. (1) explicitly modeled threshold elevation and recruitment, PTA4 remained negatively associated with suppression after age adjustment across all 98 participants (though excluding the single severe-loss participant attenuated NEA to p = 0.072 while preserving divisive normalization at p = 0.013), and 1.5x to 2.0x broadened HI filters strengthened the NH-to-HI decline in NEA w_i_. More importantly, inverse-recovery simulations with the same compressive periphery show a small positive (+0.02) estimation bias in w_i_ for HI relative to NH listeners (+0.021 vs. +0.004, SE 0.006); because the observed NH-to-HI decline (0.71 to 0.50 and 0.43) is tenfold larger and opposite in sign, it cannot reflect a threshold-induced inversion artifact. These trends align with Hots et al. (2016) and Oetting et al. (2016); in the current cohort, PTA4 accounted for less than 26% of rank variance in recovered suppression indices, although a substantial share of the unexplained variation also reflects single-visit CLS measurement noise.

The qVCV analyses connect these individual suppression differences to aided consonant-in-noise identification while highlighting clear boundaries on clinical inference. Consistent with Hajicek et al.’s (2026) finding that aided SII did not linearly predict qVCV benefit, suppression showed no statistically significant association with unaided identification (p ≥ 0.089 across all, matched, and single-block unaided controls; unaided RAU p = 0.068; quasibinomial GLM p = 0.080), although direct paired aided-minus-unaided slope contrasts did not reach statistical significance (p = 0.079 with laboratory aids; p = 0.142 with personal aids) and should therefore be interpreted descriptively. Under amplification (with Verifit target deviations averaging −2.38 dB for n = 18 laboratory aids and −12.68 dB for n = 12 personal aids), two-run averaged NEA w_i_ yielded an FDR-significant incremental gain for laboratory-fit aided pPTA (−0.53 dB, q_BH_ = 0.044) and a consistent nominal gain with nested personal aids (−0.55 dB, q_BH_ = 0.078), outperforming matched 48-observation bandwidth averaging with personal aids (p = 0.034) by factoring out recruiting pure-tone loudness slopes. Importantly, the baseline aided LOOCV RMSEs (6.78 dB with laboratory-fit aids and 8.22 dB with personal aids) sit well above the 2.24-dB single-block (100-trial) trial-sampling SD reported for qVCV pPTA (∼11% of baseline laboratory-fit mean squared error; 1.40 dB across 200 unaided trials; Hajicek et al., 2026, Sec. 2.8), showing that the prediction error reduced by across-channel suppression is predominantly model error rather than outcome trial noise even though the 0.53- to 0.55-dB gains remain modest relative to total aided variance. Two further interpretive caveats are essential. First, the nested personal-aid cohort (n = 26) is an exploratory extension rather than an independent replication, and cross-validated uncertainty intervals on pPTA RMSE reductions were wide and spanned zero in these modest samples (with additional attenuation when controlling for 4- to 8-kHz or 6- to 8-kHz thresholds with laboratory aids, p = 0.108 to 0.112, whereas personal-aid outcomes retained directional-to-nominal incremental prediction across high-frequency and speech-weighted baselines, likely because laboratory-fit fittings leave greater residual high-frequency audibility variance on consonant confusions). Second, although both weight-free RAU OLS accuracy (−1.39 RAU, p = 0.017, with 99.0% of 5-fold cross-validation splits improved though bootstrap 95% CIs spanned zero; Supplementary Sec. S4) and quasibinomial logistic GLMs (−1.72%, p = 0.010) corroborated the personal-aid effect and ruled out RAU edge-weighting artifacts, laboratory-fit accuracy was null under both RAU OLS (p = 0.538) and quasibinomial logistic GLMs (p = 0.623). Because pPTA applies cohort-fitted weights projecting consonant confusions onto PTA(1, 2, 4 kHz), this divergence between laboratory-fit pPTA and weight-free laboratory-fit accuracy represents a key limitation rather than an established functional dissociation, reinforcing the need to verify these associations on externally calibrated speech-in-noise outcomes.

Accordingly, the present associations do not yet demonstrate that suppression-guided hearing-aid fitting improves loudness comfort, gain preference, or real-world speech understanding. Rather, they motivate a concrete hypothesis for prospective testing. Threshold-based prescriptions such as NAL-NL2 (Keidser et al., 2011) apply a group-average broadband loudness constraint when setting WDRC gain, compression ratios, and output limits. Listeners with weakened across-channel suppression (low w_i_) may experience steeper broadband loudness growth and narrower usable broadband dynamic range under amplification than group-average prescriptions assume (consistent with Oetting et al., 2018). Because NEA w_i_ was orthogonal to pure-tone dynamic range DR_PT_ (*ρ*_s_ = −0.06) and retained its incremental predictive value when DR_PT_ was controlled, while peripheral recruitment (*ρ*_i_) and scalar central gain (g_c,i_) added no consistent aided benefit, individual across-channel suppression represents a parsimonious candidate predictor to evaluate prospectively in controlled hearing-aid fitting trials.

### 4.3 Measurement reliability as a central translational barrier

A central finding of the current study is that standard CLS-based suppression estimates do not yet establish a rapid, stable single-visit clinical measure. Single-run reliability inferred indirectly from separate 100-trial CLS runs was poor (w_i_ ICC(A,1) = 0.386 [95% CI: 0.175, 0.558], HI subgroup ICC = 0.316, 1-run SEM = 0.274; Table S2a and Fig. S1) because differencing independent scaling runs compounds rating variance (Shen et al., 2026). This low single-run precision explains both why single-run individualized fits did not improve cross-run loudness prediction over fixed group- or tier-level suppression constants (Table 2) and why single-run clinical deployment is not supported. Consequently, the main aided predictor relied on averaging two 100-trial runs per stimulus condition (six runs total for the 92 participants with complete retest data; three runs for the remaining 6, including 1 aided participant), and fitting Run 1 alone halved laboratory-fit LOOCV gain (−0.25 vs. −0.53 dB) and rendered personal-aid pPTA (p = 0.201) and RAU (p = 0.058) non-significant. Before any clinical fitting recommendations can be made, a prospective reliability study is required. Augmenting rapid pure-tone qCLS (or mobile rACALOS; Xu et al., 2026) with direct adaptive 1-octave loudness-matching trials could cancel shared rating variance within each trial and substantially tighten single-visit precision. As a statistical complement to protocol redesign, hierarchical Bayesian or mixed-effects partial pooling across listeners (shrinking noisy single-run parameter estimates toward cohort- or threshold-conditioned priors) could stabilize single-visit loudness and speech predictions without requiring multi-run averaging. In addition, pairing behavioral loudness profiling with objective distortion-product otoacoustic emission (DPOAE) input-output functions could constrain peripheral compression independently when separating *ρ*_i_ from w_i_ is desired.

It should also be noted that CLS-derived suppression depends on the fitting window: refitting HI participants over a fixed 50- to 100-dB SPL grid rather than loudness-anchored Soft-to-Loud categories shifted individual rankings and attenuated aided consonant prediction (Sec. S2 and Table S6a), consistent with loudness-anchored fits weighting comfortable speech loudness. Moreover, across-frequency split-half consistency substantially exceeded single-run across-session ICC (Table S2a), confirming that run-to-run scaling offsets dominate estimation variance and reinforcing fixed-level loudness matching for clinical profiling.

### 4.4 Limitations and clinical outlook

Five limitations merit consideration. First, all analyses relied on previously collected cohorts with modest aided sample sizes (n = 39 laboratory-fit and n = 26 nested personal-aid participants), monaural circumaural headphones over hearing aids during qVCV (Hajicek et al., 2026), and small Verifit real-ear subsets (n = 18 and n = 12). Furthermore, pPTA weights were trained within the same overarching BTNRH cohort, laboratory-fit aided pPTA gains did not replicate on weight-free laboratory-fit accuracy (RAU p = 0.538; quasibinomial logistic GLM p = 0.623), and cross-validated LOOCV uncertainty intervals were wide. Prospective external validation in larger sound-field cohorts using conventional sentence-in-noise and broadband comfort outcomes is required.

Second, the BTNRH CLS runs used single 1-s frozen noise tokens whose waveforms were unavailable, whereas primary modeling averaged five 500-ms tokens. Although our 1.0-s single-token sensitivity check showed virtually identical suppression estimates (*ρ*_s_ = 0.9985) and aided predictions (Table S6a), minor token-specific variance cannot be ruled out. Similarly, unaided qVCV averaged four blocks whereas aided qVCV used one block, although single-block Run-1 unaided pPTA confirmed the same null unaided association (p = 0.292).

Third, the primary peripheral model kept fixed NH gammatone filter bandwidths and estimated a single frequency-independent suppression parameter (w_i_ or p_i_) across 250 Hz to 4 kHz in a cohort predominantly composed of mild-to-moderate sloping high-frequency hearing losses. Broadened-filter checks across all 67 HI participants (1.5x and 2.0x ERB; Table S6a) confirmed that the NH-to-HI decline and aided prediction of NEA w_i_ persisted, whereas 2.0x broadening interacted with the fixed inhibitory kernel of divisive normalization. Extending the framework to ear-specific, level-dependent filter broadening (Hots et al., 2016) and frequency-specific suppression across audiometric configurations (consistent with the stronger correlations observed with 4- to 8-kHz thresholds in Table S6b) will be particularly informative for two clinically challenging populations underrepresented here: listeners with reverse-slope (low-frequency) hearing loss, for whom balancing low-frequency audibility against upward spread of masking and broadband loudness discomfort requires distinct gain and compression strategies (Kuk et al., 2003), and listeners with congenital or longstanding severe-to-profound hearing loss, who frequently exhibit atypical broadband loudness growth and gain or compression-ratio preferences compared with acquired moderate losses (Keidser et al., 2007, 2012; Convery and Keidser, 2011). Testing whether localized low-frequency loss or longstanding severe-to-profound loss selectively weakens across-channel suppression at affected frequency regions, thereby driving steeper broadband loudness summation, is an important direction for prospective clinical studies.

Fourth, the CLS stimuli spanned bandwidths up to 1 octave under monaural presentation. Global NEA and local divisive normalization diverge primarily above 1.5 octaves (Sec. S6), and everyday listening engages binaural loudness summation (Oetting et al., 2016). Prospective multi-octave and bilateral protocols are needed to separate the two mechanisms and evaluate broadband comfort directly.

Fifth, the current models are phenomenological descriptions of behavioral loudness scaling and cannot distinguish specific peripheral versus central physiological sites. Close correlation between recovered parameters and measured 1-octave bandwidth effects reflects internal parameter recovery rather than independent proof of a physiological trait; testing physiological correlates requires prospective studies pairing loudness matching with objective cochlear and neural assays.

### 4.5 Summary

Overall, across-channel loudness suppression is essential for predicting individual broadband loudness in both NH and HI listeners, declines systematically with hearing loss, and shows promising yet preliminary incremental prediction of aided consonant-in-noise identification once multi-run averaging mitigates single-run CLS noise. Across 98 independent BTNRH NH and HI participants (plus 20 independent UW SAM-tone NH participants in a cross-site fit check), incorporating across-channel loudness suppression reduced BTNRH bandwidth RMSE by 3.03 to 3.04 dB in fitted contours and 1.78 to 1.81 dB in cross-run validation relative to classical linear summation (6.80 to 6.83 dB vs. 8.61 dB), although noisy single-run fits did not outperform fixed group- or tier-level suppression constants (6.63 to 6.78 dB). Global NEA and local divisive normalization converged tightly on model-derived behavioral suppression rankings (*ρ*_s_ = 0.96), exhibited analytical and behavioral functional equivalence across bandwidths up to 1 octave, and consistently recovered a progressive hearing-loss decline alongside wide variation unexplained by PTA4. In aided consonant-in-noise identification, two-run averaged suppression indices provided FDR-significant incremental within-cohort prediction of laboratory-fit aided qVCV pPTA (NEA −0.53 dB, p = 0.0048, q_BH_ = 0.044; divisive normalization −0.40 dB, q_BH_ = 0.044; though laboratory-fit RAU p = 0.538 and quasibinomial GLM p = 0.623 were null, and 4- to 8-kHz controls attenuated pPTA to p = 0.108) and consistent nominal gains with nested personal aids (NEA pPTA −0.55 dB, p = 0.030, q_BH_ = 0.078; RAU −1.39 RAU, p = 0.017, closely matched by divisive normalization at −1.41 RAU, p = 0.017, and corroborated by quasibinomial logistic GLMs at p = 0.010 to 0.012) beyond audiometry, age, unaided performance, and pure-tone dynamic range. In unaided consonant-in-noise identification, no statistically significant association was observed beyond PTA4 and age (p = 0.089; direct paired aided-minus-unaided slope contrasts were directional but non-significant, p = 0.079 and 0.142). Given poor single-run CLS reliability (ICC = 0.39) and wide cross-validated prediction intervals, prospective reliability optimization and external validation are needed before testing suppression-guided hearing-aid fitting.

## Data Availability Statement

The BTNRH categorical loudness scaling and qVCV datasets analyzed in the current study are publicly available via Zenodo (Neely, 2026; doi: 10.5281/zenodo.23090549). The self-contained Python reproducibility script (reproduce_manuscript_analyses.py) mapping all public inputs directly to Tables 1 to 2, Figures 1 to 4, and Supplementary Tables S1 to S6 and Figures S1 to S2, together with the de-identified UW SAM-tone categorical loudness scaling boundary dataset (UW_SAM_CLS_boundaries.csv), is publicly available via Zenodo (doi: 10.5281/zenodo.24872210; https://zenodo.org/records/24872210).

## Ethics Statement

The current study involved secondary modeling analysis of de-identified human datasets originally collected under protocols reviewed and approved by the Institutional Review Boards of Boys Town National Research Hospital and the University of Washington. Written informed consent was obtained from all participants in the original studies in accordance with institutional and national ethical guidelines.

## Author Contributions

YS: Conceptualization, Formal analysis, Methodology, Software, Visualization, Writing - original draft, Writing - review and editing. AKB: Conceptualization, Investigation, Methodology, Writing - review and editing. SEH: Data curation, Investigation, Writing - review and editing. BRC: Conceptualization, Writing - review and editing. STN: Conceptualization, Data curation, Funding acquisition, Methodology, Supervision, Writing - review and editing. All authors contributed to the article and approved the submitted version.

## Acknowledgments

The authors thank the research staff and trainees at Boys Town National Research Hospital and the Applied Hearing Science Laboratory at the University of Washington who assisted with behavioral data collection and software development.

## Supplementary Material

The Supplementary Material provides fixed 13-parameter pure-tone periphery constants and the normative CU-to-sone lookup table (Sec. S1, Table S1), BTNRH Run 1 versus Run 2 test-retest reliability, split-half consistency, bandwidth-stratified retest noise, fitting-window checks, and peripheral-central separability (Sec. S2, Tables S2a and S2b, Fig. S1), UW SAM-tone cross-laboratory replication (Sec. S3, Fig. S2), extended qVCV demographics, univariate correlations, primary 18-test FDR models, RAU and quasibinomial logistic GLM secondary analyses, uncertainty intervals, Verifit checks, and pure-tone dynamic-range controls (Sec. S4, Tables S3 to S5), methodological sensitivity analyses including cross-validated NH calibration, 1.0-s single-token noise, single-block unaided qVCV, broadened HI filters, 250-Hz to 3-kHz refits, 1-dB shape-preserving cubic inversion, high-frequency threshold controls, and outlier exclusions (Sec. S5, Tables S6a and S6b), and the analytical equivalent-width derivation linking global NEA and local divisive normalization (Sec. S6, Eq. S1).

