## Supplemental materials for "Individual-level across-channel loudness suppression in normal-hearing and hearing-impaired listeners: Modeling and prediction of aided consonant-in-noise identification"

*[*]Correspondence: Yi Shen, shenyi@uw.edu*


### S1. Fixed 13-parameter pure-tone peripheries and CU-to-sone lookup table

Table S1 lists all 13 fixed peripheral parameters fitted strictly to BTNRH normal-hearing (NH) pure-tone loudness growth across 250 Hz to 4 kHz (matched directly to the submitted companion NH calibration; Shen and Neely, 2026) for classical linear summation, global neural-ensemble averaging (NEA; matched-periphery $w_0 = 0.665$; shared-periphery companion reference $w_0 = 0.636$), and local divisive normalization ($p_0 = 2.129$, $\sigma_{ERB} = 3.40$ ERBs, $s_0 = 4.06$), together with the 11-point normative ISO 16832:2006 categorical-unit (CU) to sone mapping (Rasetshwane et al., 2015; Neely et al., 2026). Outer- and middle-ear transfer gain is $\log_{10} G(f_k) = g_0 + g_1 u_c + g_2 u_c^2 + g_3 u_c^3$, where $u_c = \text{clip}(\log_{10}(f_k / 1000 \text{ Hz}), \log_{10}(0.25), \log_{10}(4.0))$, and quadratic compression coefficients in Eq. (2) are $a_k = \text{clip}(a_0 + a_1 u, 0.5, 2.0)$, $b_k = \text{clip}(b_0 + b_1 u, 0.002, 0.05)$, and $c_k = \text{clip}(c_0 + c_1 u, -5 \times 10^{-5}, -1 \times 10^{-7})$, where $u = \log_{10}(f_k / 1000 \text{ Hz})$.

Table S1. Fixed 13-parameter pure-tone periphery constants for classical linear summation, global NEA, and local divisive normalization over 250 Hz to 4 kHz, and the 11-point normative ISO 16832:2006 CU-to-sone mapping.

| Periphery parameter | Linear sum | Global NEA | Divisive norm | Normative CU → Sones |
| --- | ---: | ---: | ---: | ---: |
| $g_0$ (outer/mid-ear const.) | −0.03258 | −0.02697 | −0.01944 | CU 0 → 0.001 sone |
| $g_1$ ($u_c$ linear) | +0.14720 | +0.14804 | +0.14880 | CU 5 → 0.040 sone |
| $g_2$ ($u_c$ quadratic) | −0.25622 | −0.25496 | −0.25361 | CU 10 → 0.290 sone |
| $g_3$ ($u_c$ cubic) | +0.04953 | +0.04976 | +0.04992 | CU 15 → 1.450 sones |
| $a_0$ (quad. compr. const.) | +0.89371 | +0.88604 | +0.87614 | CU 20 → 4.580 sones |
| $a_1$ ($a_k$ freq. slope) | +0.07000 | +0.06798 | +0.06540 | CU 25 → 9.990 sones |
| $b_0$ (quad. compr. linear) | +0.02509 | +0.01666 | +0.01181 | CU 30 → 17.87 sones |
| $b_1$ ($b_k$ freq. slope) | −0.00511 | −0.00309 | −0.00260 | CU 35 → 28.54 sones |
| $c_0$ (quad. compr. quad.) | −5.028e−6 | −1.205e−6 | −1.223e−7 | CU 40 → 42.35 sones |
| $c_1$ ($c_k$ freq. slope) | −5.736e−6 | 1.646e−6 | 1.361e−7 | CU 45 → 59.71 sones |
| $\alpha$ (rate exponent) | +0.45756 | +0.46239 | +0.46814 | CU 50 → 81.06 sones |
| $\log_{10}(I_0)$ (knee) | +1.27995 | +1.27393 | +1.26673 | CU 12.5 → 0.649 sone |
| $\log_{10}(C)$ (scale const.) | −1.06172 | −1.04989 | −1.03509 | CU 22.5 → 6.764 sones |

*Note.* CU = categorical units; ERB = equivalent rectangular bandwidth; NEA = neural-ensemble averaging. Log-linear interpolation between adjacent CU knots yields additional evaluation targets of 0.108 sones (CU 7.5), 22.58 sones (CU 32.5), and 50.29 sones (CU 42.5). Group NH pure-tone RMSEs over 250 Hz to 4 kHz (1-dB log-loudness inversion) were 1.33 dB for linear summation, 1.14 dB for global NEA, and 1.84 dB for local divisive normalization.

### S2. CLS test-retest reliability, split-half consistency, bandwidth-stratified noise, fitting-window checks, and peripheral-central separability

Within the 98 BTNRH participants (one monaural test ear per participant; excluding participant HL062 for an ELC extrapolation artifact), $n = 92$ (28 NH, 64 HI) completed two independent 100-trial qCLS runs (Run 1 and Run 2) across pure tones, 1/4-octave noise, and 1-octave noise. Agreement across runs was quantified via Pearson $r$, two-way random-effects absolute-agreement intraclass correlation ICC(A,1) with exact F-based 95% confidence intervals, two-run average-measures ICC(A,2), two-run Spearman-Brown reliability computed from Pearson $r$ ($\mathrm{SB}_r = 2r / [1 + r]$), and single-run standard error of measurement, $\mathrm{SEM} = \mathrm{SD}(\text{Run 2} - \text{Run 1}) / \sqrt{2}$. Table S2a and Fig. S1 show that single-run reliability for across-channel suppression from CLS alone was poor under both models across all 92 participants (NEA $w_i$: ICC(A,1) = 0.386 [0.175, 0.558], SEM = 0.274; divisive-normalization $p_i$: ICC(A,1) = 0.357 [0.152, 0.529], SEM = 0.414; Koo and Li, 2016) and slightly lower within the HI subgroup alone (ICC(A,1) = 0.316 and 0.277) due to narrower between-listener range. Model-free observed bandwidth effects showed modestly higher single-run reliability ($d_{1,\mathrm{med}}$ ICC(A,1) = 0.453; $d_{\mathrm{obs},48}$ ICC(A,1) = 0.505), whereas NEA yielded higher retest stability for secondary parameters $\rho_i$ (HI $n = 64$) and $g_{c,i}$ ($n = 92$). In contrast to single-run across-session ICC, odd-versus-even frequency split-half consistency (250, 750, 1500, and 3000 Hz versus 500, 1000, 2000, and 4000 Hz; Table S2a) was high under both models across all 98 participants (NEA $w_i$ $r = 0.931$, full-map $\mathrm{SB}_r = 0.964$; divisive-normalization $p_i$ $r = 0.912$, $\mathrm{SB}_r = 0.954$) and within the 67 HI participants (NEA $r = 0.928$, $\mathrm{SB}_r = 0.963$; divisive normalization $r = 0.879$, $\mathrm{SB}_r = 0.936$). Note that within-visit five-component ELC smoothing across adjacent frequencies (Shen et al., 2024) elevates this split-half correlation relative to independent per-frequency peripheral refits (odd-versus-even $r = 0.52$, full-map $\mathrm{SB}_r = 0.68$), yet both analyses confirm that within-visit across-frequency consistency substantially exceeds single-run across-session test-retest ICC, indicating that run-to-run categorical scaling offsets dominate single-run estimation variance.

The right panels of Fig. S1 show behavioral separability between inferred peripheral recruiting fraction $\rho_i$ and modeled suppression across all $n = 67$ HI participants (NEA $\rho_s = 0.357$, $p = 0.0030$; divisive normalization $\rho_s = 0.354$, $p = 0.0033$; 87% variance unshared). Across all 98 participants, NEA $w_i$ reached its lower bound (0.0) in 7 (1 NH, 6 HI; 4 of 39 laboratory-aid and 4 of 26 personal-aid), exceeded 1.0 in 11 (8 NH, 3 HI), and reached its upper bound (1.3) in 4 (3 NH, 1 HI), whereas divisive-normalization $p_i$ reached 1.0 in 2 (1 NH, 1 HI) and 3.2 in 1 (1 NH, 0 HI). Recruiting fraction $\rho_i$ reached 0.0 / 1.0 in 2 / 27 participants under NEA (2 / 17 HI, 0 / 10 NH) and 6 / 34 under divisive normalization (5 / 20 HI, 1 / 14 NH). Scalar central gain $g_{c,i}$ averaged -7.0 dB (SD 9.5; NH -6.3 [10.0], HI -7.3 [9.3]) under NEA and -7.9 dB (SD 11.1; NH -5.8 [12.0], HI -8.9 [10.6]) under divisive normalization. Across the $n = 92$ two-run retest pairs, at least one single-run fit reached a parameter bound in 29 participants for NEA $w_i$ (20 at 0.0, 10 at 1.3) and 12 for divisive-normalization $p_i$ (9 at 1.0, 3 at 3.2), and Run 2 minus Run 1 central gain differences had SD = 8.3 dB under NEA (> 10 dB in 24 of 92) and 12.1 dB under divisive normalization (> 10 dB in 37 of 92). In addition, refitting the 67 HI participants over a fixed 50- to 100-dB SPL grid rather than loudness-anchored Soft-to-Loud categories (CU 12.5 to 32.5) shifted individual suppression rankings

(NEA $w_{SPL}$ mean 0.50 [SD 0.40], $\rho_s = 0.844$ vs. loudness-anchored $w_i$; divisive-normalization $p_{SPL}$ $\rho_s = 0.800$) while tracking fixed-SPL 1-octave effects tightly ($\rho_s = -0.878$) and attenuating aided qVCV prediction (Table S6a). Combining a fixed 50- to 100-dB SPL window with independent per-frequency peripheral refitting reduces concordance with loudness-anchored estimates further ($r = 0.34$ to $0.40$) and eliminates aided qVCV prediction even though each estimator tracks measured 1-octave effects ($r \sim -0.80$) within its own level range, underscoring that CLS-derived suppression depends on the fitting window.

Table S2a. Run 1 versus Run 2 test-retest reliability ($n = 92$; $n = 64$ HI for recruiting fraction $\rho$) and odd-versus-even frequency split-half consistency ($N = 98$; $n = 67$ HI) of recovered model parameters and observed bandwidth summaries from BTNRH CLS runs (250 Hz to 4 kHz).

| Parameter / measure | Model / group | n | r | ICC(A,1) [95% CI] | ICC(A,2) | SB (from r) | 1-run SEM |
| --- | ---: | ---: | ---: | ---: | ---: | ---: | ---: |
| Blend weight w (All) | Global NEA | 92 | 0.430 | 0.386 [0.175, 0.558] | 0.557 | 0.602 | 0.274 |
| Blend weight w (NH) | Global NEA | 28 | 0.400 | 0.395 [0.039, 0.664] | 0.566 | 0.572 | 0.299 |
| Blend weight w (HI) | Global NEA | 64 | 0.381 | 0.316 [0.059, 0.530] | 0.481 | 0.552 | 0.260 |
| Exponent p (All) | Divisive norm | 92 | 0.396 | 0.357 [0.152, 0.529] | 0.526 | 0.568 | 0.414 |
| Exponent p (NH) | Divisive norm | 28 | 0.349 | 0.344 [−0.020, 0.629] | 0.511 | 0.517 | 0.456 |
| Exponent p (HI) | Divisive norm | 64 | 0.330 | 0.277 [0.037, 0.488] | 0.434 | 0.496 | 0.393 |
| Recruiting $\rho$ (HI) | Global NEA | 64 | 0.563 | 0.561 [0.368, 0.708] | 0.719 | 0.721 | 0.195 |
| Recruiting $\rho$ (HI) | Divisive norm | 64 | 0.489 | 0.482 [0.272, 0.648] | 0.650 | 0.657 | 0.235 |
| Central gain $g_c$ (dB) | Global NEA | 92 | 0.680 | 0.628 [0.402, 0.766] | 0.772 | 0.810 | 5.90 dB |
| Central gain $g_c$ (dB) | Divisive norm | 92 | 0.503 | 0.444 [0.204, 0.620] | 0.615 | 0.670 | 8.53 dB |
| Observed $d_{1,med}$ (8-pt) | Model-free (All) | 92 | 0.488 | 0.453 [0.255, 0.610] | 0.623 | 0.656 | 4.62 dB |
| Observed $d_{obs,48}$ (48-pt) | Model-free (All) | 92 | 0.536 | 0.505 [0.318, 0.651] | 0.671 | 0.698 | 3.33 dB |
| Split-half odd/even w (All) | Global NEA* | 98 | 0.931 | 0.920 [0.860, 0.952] | 0.958 | 0.964 | 0.091 |
| Split-half odd/even w (HI) | Global NEA* | 67 | 0.928 | 0.920 [0.862, 0.953] | 0.958 | 0.963 | 0.082 |
| Split-half odd/even p (All) | Divisive norm* | 98 | 0.912 | 0.911 [0.870, 0.940] | 0.954 | 0.954 | 0.151 |
| Split-half odd/even p (HI) | Divisive norm* | 67 | 0.879 | 0.880 [0.812, 0.924] | 0.936 | 0.936 | 0.153 |

*Note.* CLS = categorical loudness scaling; HI = hearing-impaired; ICC(A,1) = single-measure two-way random-effects absolute-agreement intraclass correlation (with exact F-based 95% CIs); ICC(A,2) = two-run or full-map average-measures intraclass correlation; SB (from r) = Spearman-Brown reliability $2r / (1 + r)$; NEA = neural-ensemble averaging; SEM = standard error of measurement, $SD(diff) / \sqrt{2}$. *Odd-versus-even split-half rows compare four odd frequencies (250, 750, 1500, and 3000 Hz) against four even frequencies (500, 1000, 2000, and 4000 Hz) on each participant's averaged ELCs; last column gives half-map SEM.

Table S2b disaggregates single-run CLS retest error by stimulus bandwidth and loudness category across the $n = 92$ retest participants (28 NH, 64 HI; 250 Hz to 4 kHz), contrasting raw RMS single-run error ($RMS[Run\ 2 - Run\ 1] / \sqrt{2}$) with a robust median-absolute-deviation (MAD) estimator ($1.4826 \times median|Run\ 2 - Run\ 1| / \sqrt{2}$). Before prespecified screening, the single corrupted ELC ear (HL062, $n = 65$ unscreened HI) inflated raw HI pure-tone and 1/4-octave RMS errors to 22.14 and 51.81 dB at CU 12.5,

17.05 and 27.46 dB at CU 22.5, and 11.30 and 12.25 dB at CU 32.5, whereas 1-octave noise remained 3.59 to 5.14 dB. After excluding HL062 ($n = 64$ HI), only two additional HI participants (HL018 at CU 12.5 1/4-octave; HL064 at CU 22.5 and CU 32.5 pure tone) exhibited > 20-dB 0.5- to 4-kHz run-to-run profile shifts (0 in 1-octave noise and 0 in NH). Robust single-run errors were 3.61 to 4.39 dB in HI at CU 12.5 to 22.5 and were significantly lower for noise bands than pure tones at CU 32.5 in both HI (2.93 and 3.24 dB vs. 4.71 dB; Wilcoxon $p = 0.017$ and 0.005) and all 92 participants (3.50 and 3.45 dB vs. 4.92 dB; $p = 0.018$ and 0.004). Excluding HL018 and HL064 ($n = 90$; 62 HI) left single-run suppression ICCs virtually unchanged (NEA $w_i$ ICC(A,1) = 0.394; divisive-normalization $p_i$ ICC(A,1) = 0.371), confirming that poor single-run suppression reliability reflects general categorical-scaling run noise rather than isolated outlier runs.

Table S2b. Bandwidth-stratified single-run CLS retest error (dB; 250 Hz to 4 kHz) across $n = 92$ retest participants (28 NH, 64 HI, after excluding HL062), comparing raw RMS and robust MAD-based single-run errors across pure tones, 1/4-octave noise, and 1-octave noise.

| Group and loudness | n | Raw RMS (dB) Tone / 1/4-oct / 1-oct | Robust MAD (dB) Tone / 1/4-oct / 1-oct | Wilcoxon p (1/4-oct / 1-oct vs. tone) | > 20-dB runs (T / 1/4 / 1) |
|:---|---:|---:|---:|---:|---:|
| NH: Soft (CU 12.5) | 28 | 4.40 / 5.42 / 4.92 | 4.08 / 5.90 / 4.55 | 0.053 / 0.284 | 0 / 0 / 0 |
| NH: Medium (CU 22.5) | 28 | 5.09 / 4.43 / 4.53 | 4.75 / 4.19 / 3.18 | 0.867 / 0.284 | 0 / 0 / 0 |
| NH: Loud (CU 32.5) | 28 | 5.40 / 4.25 / 4.78 | 5.52 / 4.40 / 4.27 | 0.695 / 0.295 | 0 / 0 / 0 |
| HI: Soft (CU 12.5) | 64 | 4.65 / 4.66 / 5.12 | 4.12 / 3.90 / 4.39 | 0.561 / 0.332 | 0 / 1 / 0 |
| HI: Medium (CU 22.5) | 64 | 5.03 / 4.15 / 4.31 | 4.27 / 3.61 / 4.15 | 0.442 / 0.952 | 1 / 0 / 0 |
| HI: Loud (CU 32.5) | 64 | 5.15 / 3.70 / 3.59 | 4.71 / 2.93 / 3.24 | 0.017 / 0.005 | 1 / 0 / 0 |
| All: Soft (CU 12.5) | 92 | 4.58 / 4.91 / 5.06 | 4.09 / 4.38 / 4.48 | 0.567 / 0.187 | 0 / 1 / 0 |
| All: Medium (CU 22.5) | 92 | 5.05 / 4.23 / 4.38 | 4.44 / 3.82 / 3.91 | 0.471 / 0.528 | 1 / 0 / 0 |
| All: Loud (CU 32.5) | 92 | 5.22 / 3.87 / 3.99 | 4.92 / 3.50 / 3.45 | 0.018 / 0.004 | 1 / 0 / 0 |

*Note.* Raw RMS = $\text{sqrt}(\text{mean}[(\text{Run 2} - \text{Run 1})^2] / 2)$ pooled across listeners and 8 frequencies (250 Hz to 4 kHz); Robust MAD = $1.4826 \text{ x median}(|\text{Run 2} - \text{Run 1}|) / \sqrt{2}$; Wilcoxon p compares per-participant median $|\text{Run 2} - \text{Run 1}|$ between each noise bandwidth and pure tones; > 20-dB runs count participants whose 0.5- to 4-kHz mean $|\text{Run 2} - \text{Run 1}|$ exceeded 20 dB (HL018 and HL064).

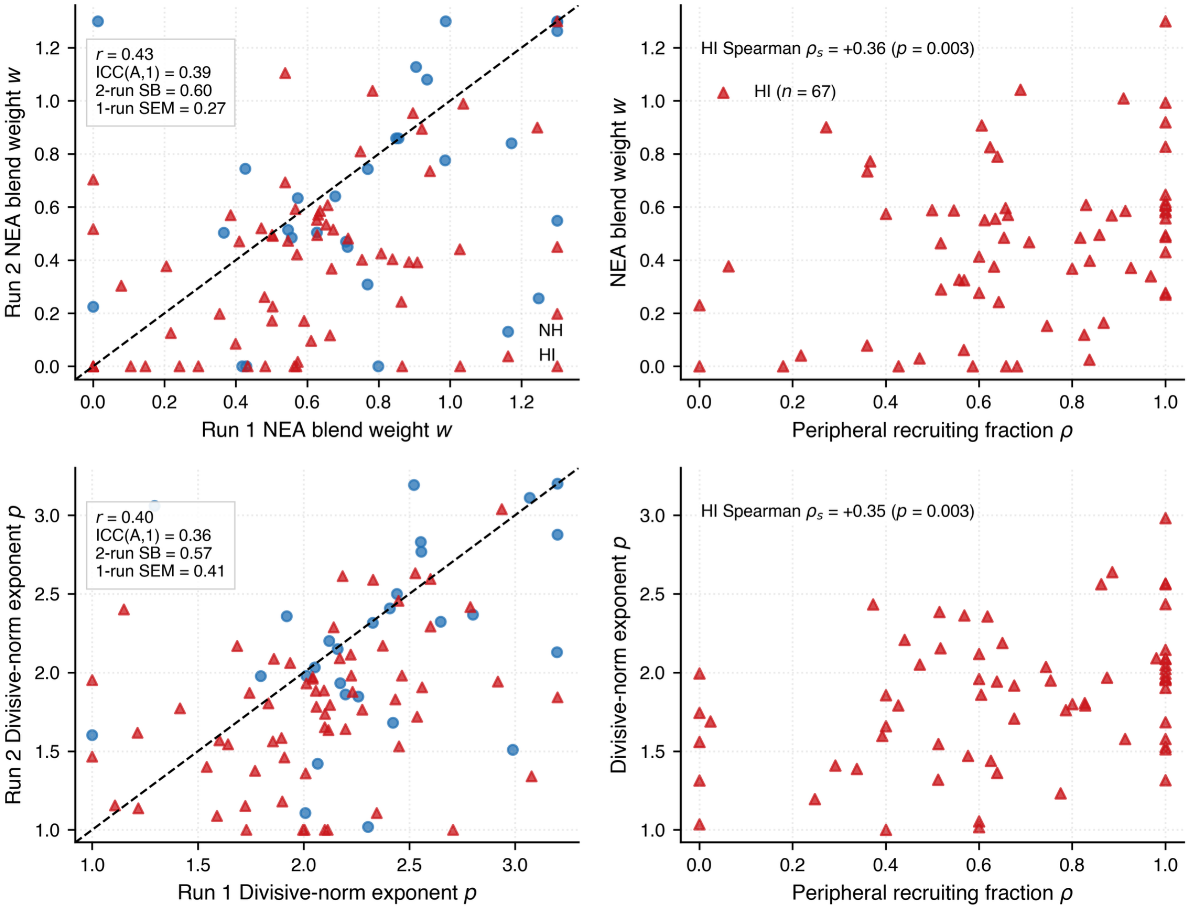


Figure S1. CLS test-retest reliability and peripheral-central parameter separability across independent BTNRH participants (250 Hz to 4 kHz). Top and bottom rows show global NEA ($w$) and local divisive normalization ($p$); left panels plot Run 2 versus Run 1 estimates ($n = 92$ retest participants), and right panels plot suppression against inferred peripheral recruiting fraction $\rho$ ($n = 67$ HI). Blue circles denote NH, red triangles denote HI, and dashed diagonals mark equality. Inset boxes report Pearson $r$, ICC(A,1), two-run Spearman-Brown (SB) reliability, single-run SEM, and HI Spearman rank correlations ($\rho_s$).

### S3. Independent-cohort replication in the UW SAM-tone NH sample

Figure S2 details independent-cohort, cross-site fit replication across $N = 20$ NH young adults tested at UW with pure tones and four 100%-modulated SAM conditions (1/4-octave, 1-octave, 20-Hz, and 100-Hz SAM; 250 Hz to 4 kHz). At medium loudness (CU 22.5), measured SAM effects averaged +1.40 dB (SD 5.14) for 1-octave SAM, -0.20 dB (5.04) for 1/4-octave SAM, -3.56 dB (6.07) for 20-Hz SAM, and -0.41 dB (4.87) for 100-Hz SAM. Recovered suppression did not differ significantly from BTNRH NH participants (NEA $w_i = 0.81$ [0.35] vs. 0.71 [0.37], $U = 246.5$, $p = 0.224$; divisive-normalization $p_i = 2.37$ [0.51] vs. 2.23 [0.53], $U = 261.5$, $p = 0.354$), tracked 1-octave SAM inversely (NEA $\rho_s = -0.732$, $p = 0.0002$; divisive normalization $\rho_s = -0.571$, $p = 0.0085$), and correlated strongly across models ($\rho_s = 0.756$). Individual fitted condition RMSEs dropped from 7.88 dB (linear summation) to 6.66 dB (NEA, $p = 3.62 \times 10^{-5}$) and 6.87 dB (divisive normalization, $p = 0.0073$; NEA vs. divisive normalization $p = 0.0064$; excluding high-variance participant P041, $n = 19$: 7.09, 5.88, and 6.06 dB, $p = 0.012$).

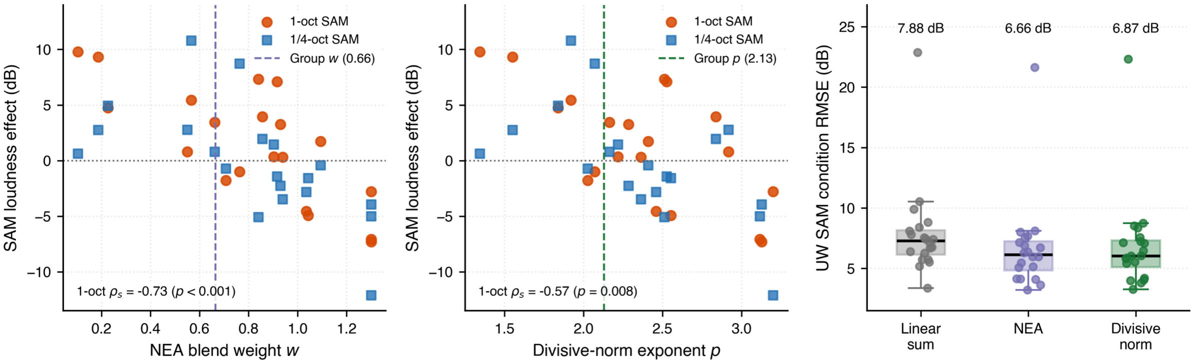


Figure S2. Independent-cohort, cross-site replication in the UW SAM-tone NH sample (N = 20 participants; 250 Hz to 4 kHz). Left and middle panels plot individual 1-octave and 1/4-octave SAM loudness effects at CU 22.5 against NEA blend weight w and divisive-normalization exponent p; the right panel compares individual fitted SAM condition RMSE distributions across linear summation, global NEA, and local divisive normalization. Orange circles and blue squares denote 1-octave and 1/4-octave SAM, vertical dashed lines mark normative group NH fits (w = 0.665; p = 2.13), and horizontal dotted lines mark zero loudness difference. Box plots show medians, interquartile ranges, 1.5x interquartile whiskers, and group mean RMSEs.

### S4. Extended qVCV demographics, validation tables, uncertainty intervals, and Verifit controls

BTNRH qVCV demographics across independent HI participants (one monaural ear each): unaided HI (n = 64; age 61.1 [12.7] years, PTA4 30.4 [11.1] dB HL, unaided pPTA 27.3 [10.4] dB HL, unaided RAU 75.3 [24.8]); laboratory-fit aided HI (n = 39; age 64.8 [11.7] years, PTA4 36.8 [8.7] dB HL, PTA[1, 2, 4 kHz] 39.3 [9.3] dB HL, unaided pPTA 32.1 [10.0] dB HL, aided RAU 70.3 [20.7]); nested personal-aid HI (n = 26, all nested within the n = 39 laboratory-fit cohort; age 67.2 [11.1] years, PTA4 39.3 [8.2] dB HL, PTA[1, 2, 4 kHz] 42.1 [8.9] dB HL, unaided pPTA 34.6 [9.1] dB HL, aided RAU 71.5 [18.7]); and unaided-only HI (n = 25; age 55.4 [12.1] years, PTA4 20.5 [5.8] dB HL, unaided pPTA 19.6 [4.9] dB HL). Secondary RAU scores were computed via Studebaker's (1985) exact 100-trial transform for each block and averaged across valid unaided blocks after excluding four clear data-entry errors in the public qVCV spreadsheet: three impossible Run-3 unaided percent-correct entries exceeding 100% (HL030, HL052, HL063) and one out-of-range Run-2 unaided pPTA entry (115.0 dB HL in unaided-only participant HL028, whose remaining three valid unaided runs averaged 21.8 dB HL).

Tables S3 to S5 provide complete univariate Spearman correlations, the primary 18-test FDR family, exploratory secondary controls (including RAU OLS and quasibinomial logistic GLMs), standardized and unstandardized regression slopes with 95% CIs, maximum VIFs, Verifit real-ear checks, and prediction-gain uncertainty intervals. Because paired LOOCV-error bootstrapping resamples overlapping cross-validation folds without refitting regression weights, we also evaluated refitted cross-validation via 200-repeat 5-fold cross-validation (CV) and 2,000-resample out-of-bag (OOB) bootstraps: Lab pPTA (+ NEA w) yielded ΔLOOCV = -0.53 dB (paired-error bootstrap 95% CI [-1.51, +0.58]; 200-repeat 5-fold CV mean -0.52 [SD 0.25], 95.5% < 0; OOB mean -0.47 [95% CI: -1.85, +1.84], 77.6% < 0); Lab pPTA (+ DivNorm p) yielded -0.40 dB (paired-error bootstrap 95% CI [-1.30, +0.62]; 200-repeat 5-fold CV mean -0.39 [SD 0.25], 94.5% < 0; OOB mean -0.34 [95% CI: -1.62, +1.78], 74.9% < 0); Pers pPTA (+ NEA w) yielded -0.55 dB (paired-error bootstrap 95% CI [-1.99, +0.97]; 200-repeat 5-fold CV mean -0.53 [SD 0.38], 92.5% < 0; OOB mean -0.52 [95% CI: -2.61, +2.56], 73.2% < 0); Pers pPTA (+ DivNorm p) yielded -0.37 dB (paired-error bootstrap 95% CI [-1.70, +1.10]; 200-repeat 5-fold CV mean -0.34 [SD

0.38], 83.0% < 0; OOB mean -0.32 [95% CI: -2.25, +2.86], 69.4% < 0); Pers RAU (+ NEA w) yielded -1.39 RAU (paired-error bootstrap 95% CI [-3.16, +0.40]; 200-repeat 5-fold CV mean -1.34 [SD 0.47], 99.0% < 0; OOB mean -1.32 [95% CI: -4.29, +3.02], 82.0% < 0); and Pers RAU (+ DivNorm p) yielded -1.41 RAU (paired-error bootstrap 95% CI [-3.17, +0.41]; 200-repeat 5-fold CV mean -1.35 [SD 0.47], 100.0% < 0; OOB mean -1.35 [95% CI: -4.17, +2.95], 82.4% < 0).

Table S3. Univariate Spearman rank correlations ($\rho_s$ (p)) across clinical covariates, pure-tone dynamic range, model-free observed bandwidth summaries, and recovered loudness-model parameters for BTNRH qVCV consonant-in-noise identification outcomes.

| Predictor | Lab Aid pPTA (n=39) | Lab Aid RAU (n=39) | Pers Aid pPTA (n=26) | Pers Aid RAU (n=26) | Unaided HI pPTA (n=64) |
| --- | ---: | ---: | ---: | ---: | ---: |
| PTA4 (dB HL) | +0.538 (<0.001) | −0.438 (0.0053) | +0.534 (0.0050) | −0.440 (0.024) | +0.684 (<0.001) |
| Age (years) | +0.360 (0.024) | −0.487 (0.0017) | +0.476 (0.014) | −0.541 (0.0043) | +0.413 (<0.001) |
| Unaided pPTA (dB HL) | +0.721 (<0.001) | −0.471 (0.0025) | +0.601 (0.0012) | −0.506 (0.0083) | 1.000 |
| $DR_{PT}$ (CU 42.5 - 7.5) | −0.120 (0.466) | +0.200 (0.223) | −0.111 (0.589) | −0.036 (0.863) | −0.377 (0.0021) |
| NEA blend weight w | −0.592 (<0.001) | +0.533 (<0.001) | −0.516 (0.0070) | +0.626 (<0.001) | −0.387 (0.0016) |
| DivNorm exponent p | −0.581 (<0.001) | +0.527 (<0.001) | −0.517 (0.0069) | +0.633 (<0.001) | −0.468 (<0.001) |
| Observed 1-oct $d_{1,med}$ (8-pt, dB) | +0.450 (0.0040) | −0.415 (0.0085) | +0.444 (0.023) | −0.572 (0.0023) | +0.263 (0.036) |
| Observed 48-pt $d_{obs,48}$ (dB) | +0.465 (0.0029) | −0.451 (0.0040) | +0.339 (0.090) | −0.484 (0.012) | +0.345 (0.0052) |
| NEA recruiting $\rho$ | −0.101 (0.542) | +0.023 (0.891) | +0.046 (0.823) | +0.070 (0.733) | −0.297 (0.017) |
| DivNorm recruiting $\rho$ | −0.279 (0.086) | +0.222 (0.175) | −0.193 (0.346) | +0.389 (0.050) | −0.242 (0.054) |
| NEA central gain $g_c$ | −0.315 (0.051) | +0.433 (0.0059) | −0.132 (0.519) | +0.269 (0.184) | −0.043 (0.739) |
| DivNorm central gain $g_c$ | −0.335 (0.037) | +0.409 (0.0097) | −0.164 (0.424) | +0.279 (0.167) | −0.175 (0.167) |

*Note.* CU = categorical units; $d_{1,med}$ = mean 1-octave bandwidth effect at CU 22.5 (8 observations); $d_{obs,48}$ = matched 48-observation bandwidth average; DivNorm = local divisive normalization; $DR_{PT}$ = pure-tone dynamic range (CU 42.5 minus CU 7.5); NEA = neural-ensemble averaging; pPTA = predicted pure-tone average from consonant confusion matrices; PTA4 = four-frequency pure-tone average (0.5, 1, 2, 4 kHz); RAU = Studebaker (1985) rationalized arcsine units.

Table S4. Primary 18-test BTNRH qVCV nested OLS regression, Benjamini-Hochberg false discovery rate ($q_{BH}$), and exact leave-one-out cross-validation (LOOCV) results across laboratory-fit aided (n = 39), nested personal-aid (n = 26), and unaided (n = 64) HI participants.

| Cohort and nested model | n | Base $R^2$ → Full $R^2$ | $\Delta R^2$ | Partial F (p / $q_{BH}$) | LOOCV Base → Full (dB) | ΔLOOCV (dB) |
| --- | ---: | ---: | ---: | ---: | ---: | ---: |
| Lab Aid pPTA: Baseline + NEA w | 39 | 0.616 → 0.698 | +0.081 | 9.13 (0.0048 / 0.044) | 6.78 → 6.25 | −0.53 |
| Lab Aid pPTA: Baseline + DivNorm p | 39 | 0.616 → 0.684 | +0.068 | 7.31 (0.011 / 0.044) | 6.78 → 6.38 | −0.40 |
| Lab Aid pPTA: Baseline + $d_{1,med}$ (8-pt) | 39 | 0.616 → 0.682 | +0.065 | 6.99 (0.012 / 0.044) | 6.78 → 6.39 | −0.39 |
| Lab Aid pPTA: Baseline + $d_{obs,48}$ (48-pt) | 39 | 0.616 → 0.679 | +0.062 | 6.59 (0.015 / 0.044) | 6.78 → 6.43 | −0.35 |

| Cohort and nested model | n | Base $R^2$ → Full $R^2$ | $\Delta R^2$ | Partial F (p / $q_{BH}$) | LOOCV Base → Full (dB) | ΔLOOCV (dB) |
|---|---|---|---|---|---|---|
| Lab Aid pPTA: Baseline + NEA $\rho$ | 39 | 0.616 → 0.632 | +0.016 | 1.48 (0.233 / 0.299) | 6.78 → 6.76 | −0.02 |
| Lab Aid pPTA: Baseline + DivNorm $\rho$ | 39 | 0.616 → 0.685 | +0.069 | 7.44 (0.010 / 0.044) | 6.78 → 6.23 | −0.55 |
| Lab Aid pPTA: Baseline + NEA $g_c$ | 39 | 0.616 → 0.654 | +0.037 | 3.66 (0.064 / 0.105) | 6.78 → 6.61 | −0.17 |
| Lab Aid pPTA: Baseline + NEA (w, $\rho$, $g_c$) | 39 | 0.616 → 0.701 | +0.084 | 3.01 (0.045 / 0.089) | 6.78 → 6.65 | −0.14 |
| Lab Aid pPTA: Baseline + $DR_{PT}$ → + NEA w | 39 | 0.668 → 0.736 | +0.068 | 8.49 (0.0064 / 0.044) | 6.46 → 5.91 | −0.55 |
| Pers Aid pPTA: Baseline + NEA w | 26 | 0.596 → 0.678 | +0.083 | 5.39 (0.030 / 0.078) | 8.22 → 7.67 | −0.55 |
| Pers Aid pPTA: Baseline + DivNorm p | 26 | 0.596 → 0.664 | +0.068 | 4.25 (0.052 / 0.093) | 8.22 → 7.85 | −0.37 |
| Pers Aid pPTA: Baseline + $d_{obs,48}$ (48-pt) | 26 | 0.596 → 0.628 | +0.033 | 1.85 (0.188 / 0.260) | 8.22 → 8.61 | +0.38 |
| Pers Aid pPTA: Baseline + NEA $\rho$ | 26 | 0.596 → 0.601 | +0.005 | 0.28 (0.602 / 0.723) | 8.22 → 8.57 | +0.35 |
| Pers Aid pPTA: Baseline + NEA $g_c$ | 26 | 0.596 → 0.596 | +0.000 | 0.00 (0.969 / 0.969) | 8.22 → 8.60 | +0.37 |
| Pers Aid pPTA: Baseline + $DR_{PT}$ → + NEA w | 26 | 0.604 → 0.678 | +0.075 | 4.65 (0.043 / 0.089) | 8.40 → 7.91 | −0.49 |
| Unaided pPTA: PTA4+Age + NEA w (control) | 64 | 0.558 → 0.579 | +0.021 | 2.99 (0.089 / 0.133) | 7.14 → 7.11 | −0.04 |
| Unaided pPTA: PTA4+Age + NEA $\rho$ (control) | 64 | 0.558 → 0.558 | +0.000 | 0.03 (0.865 / 0.916) | 7.14 → 7.24 | +0.10 |
| Unaided pPTA: PTA4+Age + NEA $g_c$ (control) | 64 | 0.558 → 0.559 | +0.001 | 0.17 (0.684 / 0.769) | 7.14 → 7.26 | +0.11 |

*Note.* For aided outcomes, Baseline = PTA4 + age + unaided qVCV pPTA; for unaided outcomes, the baseline is PTA4 + age. $d_{1,med}$ = 8-point 1-octave summation; $d_{obs,48}$ = 48-point observed bandwidth average; $DR_{PT}$ = pure-tone dynamic range (CU 42.5 minus 7.5); LOOCV = leave-one-out cross-validation RMSE; $q_{BH}$ = Benjamini-Hochberg FDR-adjusted p across all 18 primary tests (single-predictor max VIF ≤ 2.20; 3-parameter joint model max VIF = 2.84). Values of $\Delta R^2$ are computed from unrounded $R^2$ estimates. All 26 personal-aid participants are nested within the 39 laboratory-fit participants. Negative ΔLOOCV indicates improved cross-validated prediction; complete standardized slopes, 95% CIs, exploratory secondary controls, aided RAU OLS, and quasibinomial logistic GLM analyses appear in Table S5.

Table S5. Complete standardized coefficients ($\beta_{std}$), unstandardized slopes with 95% confidence intervals ($\beta$ [95% CI]), maximum VIF, partial F (p), and exact LOOCV RMSE changes across primary Table S4 single-predictor models and exploratory secondary controls (Verifit real-ear subsets, Run-1-only w, Studebaker [1985] rationalized arcsine units [RAU], and quasibinomial logistic GLMs on raw 100-trial recognition proportions).

| Cohort and nested model | n | $\Delta R^2$ / $\varphi$ | Partial F (p) | $\beta_{std}$ | $\beta$ [95% CI] | ΔLOOCV | VIF |
|---|---|---|---|---|---|---|---|
| Lab pPTA: Baseline + NEA w | 39 | +0.081 | 9.13 (0.0048) | −0.316 | −10.16 [−17.00, −3.33] | −0.53 dB | 2.00 |
| Lab pPTA: Baseline + DivNorm p | 39 | +0.068 | 7.31 (0.011) | −0.298 | −6.54 [−11.46, −1.63] | −0.40 dB | 2.00 |
| Lab pPTA: Baseline + $d_{1,med}$ (8-pt) | 39 | +0.065 | 6.99 (0.012) | +0.270 | +0.54 [+0.13, +0.96] | −0.39 dB | 1.90 |

| Cohort and nested model | n | $\Delta R^2$ / $\varphi$ | Partial F (p) | $\beta_{std}$ | $\beta$ [95% CI] | ΔLOOCV | VIF |
|---|---|---|---|---|---|---|---|
| Lab pPTA: Baseline + $d_{obs,48}$ (48-pt) | 39 | +0.062 | 6.59 (0.015) | +0.267 | +0.72 [+0.15, +1.29] | −0.35 dB | 1.87 |
| Lab pPTA: Baseline + NEA $\rho$ | 39 | +0.016 | 1.48 (0.233) | −0.134 | −5.68 [−15.17, +3.82] | −0.02 dB | 1.88 |
| Lab pPTA: Baseline + DivNorm $\rho$ | 39 | +0.069 | 7.44 (0.010) | −0.285 | −10.58 [−18.47, −2.70] | −0.55 dB | 1.86 |
| Lab pPTA: Baseline + NEA $g_c$ | 39 | +0.037 | 3.66 (0.064) | −0.201 | −0.23 [−0.47, +0.01] | −0.17 dB | 1.85 |
| Lab pPTA: Baseline + Run-1 NEA w | 39 | +0.050 | 5.13 (0.030) | −0.269 | −8.06 [−15.29, −0.83] | −0.25 dB | 2.22 |
| Lab pPTA: Baseline + $DR_{PT}$ → + NEA w | 39 | +0.068 | 8.49 (0.0064) | −0.291 | −9.36 [−15.90, −2.82] | −0.55 dB | 2.20 |
| Lab pPTA: Baseline + $DR_{PT}$ → + DivNorm p | 39 | +0.060 | 7.33 (0.011) | −0.282 | −6.18 [−10.82, −1.54] | −0.47 dB | 2.20 |
| Lab pPTA: Baseline + Verifit SII → + NEA w* | 18 | +0.060 | 4.33 (0.060) | −0.307 | −9.52 [−19.48, +0.45] | −0.78 dB | 4.44 |
| Lab RAU: Baseline ($RAU_u$) + NEA w | 39 | +0.007 | 0.39 (0.538) | +0.094 | +6.28 [−14.24, +26.79] | +0.79 RAU | 2.60 |
| Lab % (qGLM): Baseline ($PC_u$) + NEA w† | 39 | $\varphi$ = 15.22 | 0.25 (0.623) | logit | +0.27 [−0.85, +1.40] | +0.27% | n/a |
| Lab % (qGLM): Baseline ($PC_u$) + DivNorm p† | 39 | $\varphi$ = 15.02 | 0.11 (0.741) | logit | +0.13 [−0.64, +0.90] | +0.39% | n/a |
| Pers pPTA: Baseline + NEA w | 26 | +0.083 | 5.39 (0.030) | −0.313 | −12.89 [−24.43, −1.35] | −0.55 dB | 1.90 |
| Pers pPTA: Baseline + DivNorm p | 26 | +0.068 | 4.25 (0.052) | −0.284 | −7.75 [−15.57, +0.06] | −0.37 dB | 1.92 |
| Pers pPTA: Baseline + $d_{1,med}$ (8-pt) | 26 | +0.026 | 1.45 (0.242) | +0.175 | +0.44 [−0.32, +1.21] | +0.68 dB | 1.87 |
| Pers pPTA: Baseline + $d_{obs,48}$ (48-pt) | 26 | +0.033 | 1.85 (0.188) | +0.189 | +0.61 [−0.32, +1.54] | +0.38 dB | 1.84 |
| Pers pPTA: Baseline + Run-1 NEA w | 26 | +0.031 | 1.74 (0.201) | −0.211 | −8.70 [−22.41, +5.01] | +0.37 dB | 2.38 |
| Pers pPTA: Baseline + NEA $\rho$ | 26 | +0.005 | 0.28 (0.602) | +0.084 | +4.26 [−12.48, +21.01] | +0.35 dB | 1.94 |
| Pers pPTA: Baseline + NEA $g_c$ | 26 | +0.000 | 0.00 (0.969) | +0.006 | +0.01 [−0.39, +0.40] | +0.37 dB | 1.90 |
| Pers pPTA: Baseline + $DR_{PT}$ → + NEA w | 26 | +0.075 | 4.65 (0.043) | −0.309 | −12.73 [−25.04, −0.41] | −0.49 dB | 1.95 |
| Pers pPTA: Baseline + Target dev. → + NEA w* | 12 | +0.110 | 5.71 (0.054) | −0.373 | −14.45 [−29.25, +0.35] | −1.93 dB | 2.74 |
| Pers RAU: Baseline ($RAU_u$) + NEA w | 26 | +0.086 | 6.68 (0.017) | +0.338 | +23.21 [+4.53, +41.88] | −1.39 RAU | 2.72 |
| Pers RAU: Baseline ($RAU_u$) + Run-1 NEA w | 26 | +0.057 | 4.03 (0.058) | +0.313 | +21.51 [−0.77, +43.80] | −0.42 RAU | 3.61 |
| Pers RAU: Baseline ($RAU_u$) + DivNorm p | 26 | +0.086 | 6.72 (0.017) | +0.341 | +15.49 [+3.06, +27.93] | −1.41 RAU | 2.78 |
| Pers RAU: Baseline ($RAU_u$) + $d_{obs,48}$ (48-pt) | 26 | +0.047 | 3.17 (0.090) | −0.232 | −1.25 [−2.72, +0.21] | −0.38 RAU | 2.50 |
| Pers RAU: Baseline ($RAU_u$) + Target dev. → + NEA w* | 12 | +0.220 | 5.76 (0.053) | +0.669 | +41.93 [−0.82, +84.67] | −2.89 RAU | 4.95 |
| Pers % (qGLM): Baseline ($PC_u$) + NEA w† | 26 | $\varphi$ = 4.95 | 7.91 (0.010) | logit | +1.21 [+0.30, +2.12] | −1.72% | n/a |

| Cohort and nested model | n | $\Delta R^2$ / $\varphi$ | Partial F (p) | $\beta_{std}$ | $\beta$ [95% CI] | ΔLOOCV | VIF |
|---|---|---|---|---|---|---|---|
| Pers % (qGLM): Baseline ($PC_u$) + DivNorm p† | 26 | $\varphi$ = 4.98 | 7.63 (0.012) | logit | +0.78 [+0.19, +1.38] | −1.58% | n/a |
| Pers % (qGLM): Baseline ($PC_u$) + $d_{obs,48}$† | 26 | $\varphi$ = 5.74 | 3.71 (0.068) | logit | −0.06 [−0.13, +0.01] | −0.46% | n/a |
| Unaided pPTA: PTA4+Age + NEA w | 64 | +0.021 | 2.99 (0.089) | −0.151 | −5.21 [−11.24, +0.82] | −0.04 dB | 1.25 |
| Unaided pPTA: PTA4+Age + DivNorm p | 64 | +0.021 | 2.97 (0.090) | −0.162 | −3.91 [−8.45, +0.63] | −0.03 dB | 1.31 |
| Unaided pPTA: PTA4+Age + $DR_{PT}$ | 64 | +0.000 | 0.00 (0.978) | +0.003 | +0.00 [−0.20, +0.21] | +0.11 dB | 1.84 |
| Unaided RAU: PTA4+Age + NEA w | 64 | +0.021 | 3.45 (0.068) | +0.151 | +12.50 [−0.97, +25.97] | −0.20 RAU | 1.25 |
| Unaided % (qGLM): PTA4+Age + NEA w† | 64 | $\varphi$ = 37.50 | 3.16 (0.080) | logit | +0.59 [−0.08, +1.27] | −0.20% | n/a |

*Note.* For aided pPTA, Baseline = PTA4 + age + unaided pPTA; for aided RAU, Baseline ($RAU_u$) = PTA4 + age + unaided RAU (averaged across valid 100-trial blocks); for quasibinomial logistic GLMs (qGLM), Baseline ($PC_u$) = PTA4 + age + unaided percent correct; SII = Speech Intelligibility Index; VIF = maximum variance inflation factor. *Target dev. denotes mean 0.5- to 4-kHz personal-aid 65-dB SPL real-ear response minus NAL-NL2 target SPL from available Verifit records; because these subsets fit five predictors plus intercept on small samples (n = 18, df = 12, VIF = 4.44 in lab; n = 12, df = 6, VIF = 2.74 to 4.95 in personal aids), they are strictly preliminary corroborative checks. †Quasibinomial logistic GLMs model 100-trial consonant recognition proportions with logit link and Pearson overdispersion scale phi (column 3), reporting quasi-F deviance-drop tests (column 4), log-odds slopes with quasi-t 95% CIs (column 6), and leave-one-out cross-validated RMSE change in percentage points (column 7).

### S5. Methodological sensitivity analyses (calibration, screening, frequency range, inversion, and high-frequency controls)

Table S6a summarizes 14 targeted sensitivity checks: (1) simultaneous PTA4 + age OLS across all 98 participants (VIF = 1.75); (2) exclusion of boundary-censored participants and the single severe-loss CLS-only participant HL038 (PTA4 = 81.2 dB HL); (3) strict PTA4 > 20 dB HL reclassification (note: the 16 enrolled HI participants with PTA4 ≤ 20 dB HL averaged 17.0 dB HL PTA4 with elevated high-frequency thresholds of 24.4, 34.4, and 32.2 dB HL at 4, 6, and 8 kHz); (4) equal-weight (1, 1, 1) refitting; (5) matched unaided subsets, single-block Run-1 unaided pPTA, PTA(1, 2, 4 kHz), $w_i = 0$ floor exclusions, and single-run participant HL065 exclusion; (6) fixing NH $\rho_i = 0$; (7) 5-fold cross-validated NH pure-tone periphery calibration across the 31 BTNRH NH participants; (8) refitting all 98 participants with single 1.0-s frozen noise tokens (200-ms ramps); (9) broadened HI gammatone filters (1.5x and 2.0x ERB across all 67 HI participants); (10) direct paired aided-minus-unaided slope contrasts; (11) automated contour-monotonicity and physiological-bounds screening ($min_f$[CU 50 - CU 5] ≥ 8.0 dB and $max_f$[CU 5] ≤ 130.0 dB SPL across all 10 audiometric frequencies), which corroborated exclusion of HL062 (min span -83.8 dB across 10 frequencies and -40.3 dB over 250 Hz to 4 kHz; max CU 5 = 251.0 dB SPL) and flagged one additional HI participant, HL069, solely at the PCA-extrapolated 8-kHz boundary (8-kHz threshold 120 dB HL; 10-frequency min span -3.6 dB, max CU 5 = 134.9 dB SPL), whereas within our modeled 250-Hz to 4-kHz range HL069 was strictly monotonic across CU 12.5 to 32.5 (min span +28.0 dB, max

CU 5 = 97.1 dB SPL); (12) restricting all fits to 250 Hz to 3 kHz (excluding 4 kHz to verify that the -1.4-dB 4-kHz ER-3A roll-off did not drive any result); (13) fixed 50- to 100-dB SPL fitting window across the 67 HI participants; and (14) numerical level-inversion check comparing the primary 1-dB log-loudness lookup grid against 1-dB shape-preserving cubic Hermite (PCHIP) interpolation (note: parameter optimization operates directly in $\log_{10}$-sone space, so all fitted parameters and qVCV regressions are invariant to the lookup grid).

Table S6a. Summary of age-adjusted, boundary-censoring, outlier (HL038, HL069), equal-weight, matched and single-block unaided, PTA(1, 2, 4 kHz), cross-validated NH calibration, 1.0-s single-token noise, broadened HI gammatone filter, 250-Hz to 3-kHz, fixed 50- to 100-dB SPL window, and 1-dB PCHIP inversion sensitivity analyses.

| Sensitivity analysis | Model / condition | Key metric | Result | Statistical test / rank corr. |
| :--- | ---: | ---: | ---: | ---: |
| Age-adjusted PTA4 (N=98) | NEA w ~ PTA4 + Age | PTA4 $\beta_{std}$ / Age $\beta_{std}$ | −0.264 / −0.201 | PTA4 p = 0.034; Age p = 0.105 |
| Age-adjusted PTA4 (N=98) | DivNorm p ~ PTA4 + Age | PTA4 $\beta_{std}$ / Age $\beta_{std}$ | −0.320 / −0.237 | PTA4 p = 0.0074; Age p = 0.045 |
| Age-adjusted HI only (n=67) | DivNorm p ~ PTA4 + Age | PTA4 $\beta_{std}$ / Age $\beta_{std}$ | −0.310 / −0.264 | PTA4 p = 0.011; Age p = 0.030 |
| Excl. boundary-censored | NEA w (n=87) / DivNorm p (n=95) | PTA4 $\beta_{std}$ (adj. Age) | −0.295 / −0.350 | p = 0.025 / p = 0.0035 |
| Excl. severe outlier HL038 | NEA w / DivNorm p (n=97) | PTA4 $\beta_{std}$ (adj. Age) | −0.231 / −0.305 | p = 0.072 / p = 0.013 |
| Excl. 8-kHz bound ear HL069 | NEA w / DivNorm p (n=97; n=91 ret.) | Age-adj PTA4 / Retest ICC | −0.262, −0.318 / 0.402, 0.370 | PTA4 p = 0.037 / 0.0081; NH-HI p ≤ 0.0015 |
| Excl. 8-kHz bound ear HL069 | Lab Aid (n=38) + NEA w / DivNorm p | $\Delta R^2$ / ΔLOOCV | +0.080 (−0.53) / +0.067 (−0.40) | p = 0.0056 / p = 0.012 |
| Strict PTA4 > 20 dB HL split | NEA w / DivNorm p (n=47 vs 51) | Group means | 0.65 vs 0.44 / 2.17 vs 1.78 | p = 0.0013 / p <0.001 |
| 5-fold CV NH periphery | Held-out NH (n=31) w / p | Mean orig → held-out | 0.706 → 0.697 / 2.23 → 2.12 | $\rho_s$ = 0.979 / 0.960 |
| 1.0-s single-token noise | NEA w / DivNorm p (N=98) | Mean 500ms → 1s (MAD) | 0.539 → 0.537 (0.005) / 1.97 → 1.96 | $\rho_s$ = 0.9985 / 0.9997 |
| 1.0-s single-token noise | Lab (n=39) / Pers (n=26) + NEA w | $\Delta R^2$ / ΔLOOCV | +0.081 (−0.51) / +0.084 (−0.58) | p = 0.0050 / p = 0.029 |
| Equal weights (1, 1, 1) | NEA w / DivNorm p (N=98) | Rank corr. vs (1, 2, 3) | Mean 0.501 / 1.904 | $\rho_s$ = 0.988 / 0.983 |
| Equal weights (1, 1, 1) | Lab (n=39) / Pers (n=26) + NEA w | $\Delta R^2$ / ΔLOOCV | +0.077 (−0.49) / +0.077 (−0.51) | p = 0.0060 / p = 0.037 |
| 250 Hz to 3 kHz (excl. 4 kHz) | NEA w / DivNorm p (N=98) | NH vs HI / Age-adj PTA4 | 0.76 vs 0.52 / −0.283, −0.321 | $\rho_s$ = 0.967 / 0.985; PTA4 p ≤ 0.024 |
| 250 Hz to 3 kHz (excl. 4 kHz) | Lab (n=39) / Pers (n=26) + NEA w | $\Delta R^2$ / ΔLOOCV (pPTA; Pers RAU) | +0.074 (−0.48) / +0.059 (−0.19) | p = 0.0075 / 0.071; Pers RAU −0.90, p = 0.039 |

| Sensitivity analysis | Model / condition | Key metric | Result | Statistical test / rank corr. |
|---|---:|---:|---:|---:|
| Fixed 50−100 dB SPL window | HI (n=67) w_SPL / p_SPL | Mean (SD) / vs CU $\rho_s$ | w_SPL 0.50 (0.40) | $\rho_s$ = 0.844 (w) / 0.800 (p) |
| Fixed 50−100 dB SPL window | Lab (n=39) / Pers (n=26) + w_SPL | $\Delta R^2$ / ΔLOOCV (p_SPL in note) | +0.057 (−0.32) / +0.071 (−0.47) | p = 0.020 / 0.047 (p_SPL p = 0.092 / 0.090) |
| 1-dB PCHIP inversion | Fitted (N=98) vs 1-dB log-loud. | BW RMSE LinSum / NEA / DivNorm (dB) | 7.79, 4.76, 4.75 | Shift ≤ 0.01 dB; params invariant |
| Matched unaided (aided HI) | Unaided PTA4+Age + NEA w (n=39 / 26) | $\Delta R^2$ / ΔLOOCV | +0.041 (−0.05) / +0.019 (+0.20) | p = 0.099 / p = 0.382 |
| Single-block Run-1 unaided | Unaided R1 PTA4+Age + NEA w (n=64) | $\Delta R^2$ / ΔLOOCV | +0.010 / +0.07 dB | p = 0.292 |
| PTA(1, 2, 4 kHz) baseline | Lab (n=39) / Pers (n=26) + NEA w | $\Delta R^2$ / ΔLOOCV | +0.077 (−0.54) / +0.083 (−0.47) | p = 0.0047 / p = 0.024 |
| Excl. w = 0 floor | Lab (n=35) / Pers (n=22) + NEA w | $\Delta R^2$ / ΔLOOCV | +0.077 (−0.39) / +0.136 (−1.28) | p = 0.016 / p = 0.0046 |
| Excl. 1-run HL065 | Lab (n=38) / Pers (n=25) + NEA w | $\Delta R^2$ / ΔLOOCV | +0.089 (−0.57) / +0.097 (−0.64) | p = 0.0040 / p = 0.024 |
| NH fixed $\rho$ = 0 (n=31) | NEA w / DivNorm p | Mean free → fixed | 0.706 → 0.721 / 2.23 → 2.24 | $\rho_s$ = 0.993 / 0.997 |
| Broad HI filters 1.5x ERB | NEA w / DivNorm p (n=67 HI) | HI mean (SD) vs NH | 0.414 (0.341) / 1.954 (0.519) | vs NH $p < 0.001$ / 0.010; $\rho_s$ ≥ 0.954 |
| Broad HI filters 1.5x ERB | Lab Aid Baseline + broad w (n=39) | $\Delta R^2$ / ΔLOOCV | +0.077 / −0.47 dB | F = 8.47, p = 0.0063 |
| Broad HI filters 2.0x ERB | NEA w / DivNorm p (n=67 HI) | HI mean (SD) vs NH | 0.388 (0.382) / 2.128 (0.585) | vs NH $p < 0.001$ / 0.310; $\rho_s$ 0.959 / 0.723 |
| Broad HI filters 2.0x ERB | Lab Aid Baseline + broad w (n=39) | $\Delta R^2$ / ΔLOOCV | +0.064 / −0.35 dB | F = 6.80, p = 0.013 |
| Paired aided - unaided slope | Lab (n=39) / Pers (n=26) adj. PTA4+Age | $\Delta\beta$ [95% CI] | −6.79 [−14.42, +0.84] / −9.73 [−23.00, +3.53] | p = 0.079 / p = 0.142 |

*Note.* All aided models adjust for the clinical baseline (PTA4 + age + unaided pPTA); unaided models adjust for PTA4 + age. Under 1-dB PCHIP inversion versus the primary 1-dB log-loudness grid, fitted bandwidth RMSEs shifted by ≤ 0.01 dB and fitted pure-tone RMSEs remained identical to two decimal places (8.81, 8.28, and 7.81 dB). ERB = equivalent rectangular bandwidth; MAD = mean absolute difference; PCHIP = piecewise cubic Hermite interpolating polynomial; PTA4 = four-frequency pure-tone average (0.5, 1, 2, 4 kHz); $\rho_s$ = Spearman rank correlation.

Table S6b details expanded high-frequency and speech-weighted audiometric threshold controls computed strictly from each participant's complete test-ear audiogram (n = 39 laboratory-fit, n = 26 personal-aid; 0 missing values). Across the 67 HI participants, both suppression parameters correlated more strongly with mean 4- to 8-kHz thresholds (NEA $w_i$ $\rho_s$ = -0.461, $p = 8.47 \times 10^{-5}$; divisive-normalization $p_i$ $\rho_s$ = -0.539, $p = 2.48 \times 10^{-6}$) and 6- to 8-kHz thresholds ($\rho_s$ = -0.431 and -0.494) than with PTA4 ($\rho_s$ = -0.279 and -0.445); measured 1-octave bandwidth effects at CU 22.5 likewise tracked 4-

to 8-kHz thresholds ($\rho_s = +0.379$, $p = 0.0015$) more closely than PTA4 ($\rho_s = +0.139$, $p = 0.260$). Adding test-ear 4- to 8-kHz or 6- to 8-kHz thresholds to the laboratory-fit clinical baseline substantially raised baseline $R^2$ (0.616 to 0.746 and 0.745), attenuating incremental suppression prediction (NEA $w_i$ $p = 0.108$ to 0.112; speech-weighted PTA[0.25, 1.5, 4, 8 kHz] + PTA[1, 2, 4 kHz] + unaided pPTA baseline $p = 0.058$, or $p = 0.053$ with age). In personal aids, adding 4- to 8-kHz or 6- to 8-kHz thresholds barely shifted the baseline ($R^2$ 0.596 to 0.613 and 0.608), and NEA $w_i$ retained larger directional-to-nominal incremental gains across high-frequency and speech-weighted baselines on both pPTA (-0.30 to -0.51 dB, $p = 0.022$ to 0.058) and weight-free Studebaker RAU (-0.53 to -1.08 RAU, $p = 0.027$ to 0.100).

Table S6b. Side-by-side high-frequency (4, 6, 8 kHz and 6, 8 kHz) and speech-weighted (PTA[0.25, 1.5, 4, 8 kHz] + PTA[1, 2, 4 kHz]) test-ear threshold sensitivity controls for both global NEA w and local divisive-normalization p on aided qVCV pPTA (dB) and Studebaker (1985) RAU across laboratory-fit (n = 39) and nested personal-aid (n = 26) HI participants.

| Cohort, outcome, and baseline | n | Base $R^2$ | NEA w: $\Delta R^2$ / F (p) / ΔLOOCV | DivNorm p: $\Delta R^2$ / F (p) / ΔLOOCV |
| --- | --- | --- | --- | --- |
| Lab pPTA: Base + PTA(4, 6, 8 kHz) | 39 | 0.746 | +0.019 / 2.72 (0.108) / −0.04 dB | +0.016 / 2.15 (0.152) / +0.01 dB |
| Lab pPTA: Base + PTA(6, 8 kHz) | 39 | 0.745 | +0.019 / 2.67 (0.112) / −0.02 dB | +0.015 / 2.10 (0.157) / +0.03 dB |
| Lab pPTA: PTA_SW + PTA124 + Unaided | 39 | 0.722 | +0.028 / 3.85 (0.058) / −0.03 dB | +0.020 / 2.68 (0.111) / +0.05 dB |
| Lab pPTA: PTA_SW + PTA124 + Age + Un. | 39 | 0.729 | +0.029 / 4.02 (0.053) / −0.05 dB | +0.022 / 2.98 (0.094) / +0.02 dB |
| Lab RAU: Base + PTA(4, 6, 8 kHz) | 39 | 0.413 | +0.005 / 0.31 (0.584) / +0.41 RAU | +0.002 / 0.11 (0.745) / +0.57 RAU |
| Lab RAU: Base + PTA(6, 8 kHz) | 39 | 0.425 | +0.001 / 0.08 (0.780) / +0.54 RAU | +0.000 / 0.01 (0.931) / +0.67 RAU |
| Lab RAU: PTA_SW + PTA124 + Unaided | 39 | 0.411 | +0.002 / 0.11 (0.737) / +0.56 RAU | +0.001 / 0.04 (0.848) / +0.60 RAU |
| Pers pPTA: Base + PTA(4, 6, 8 kHz) | 26 | 0.613 | +0.065 / 4.04 (0.058) / −0.30 dB | +0.050 / 3.00 (0.099) / −0.08 dB |
| Pers pPTA: Base + PTA(6, 8 kHz) | 26 | 0.608 | +0.072 / 4.47 (0.047) / −0.43 dB | +0.057 / 3.37 (0.081) / −0.21 dB |
| Pers pPTA: PTA_SW + PTA124 + Unaided | 26 | 0.566 | +0.083 / 5.00 (0.036) / −0.35 dB | +0.064 / 3.64 (0.070) / −0.12 dB |
| Pers pPTA: PTA_SW + PTA124 + Age + Un. | 26 | 0.626 | +0.088 / 6.17 (0.022) / −0.51 dB | +0.071 / 4.70 (0.042) / −0.27 dB |
| Pers RAU: Base + PTA(4, 6, 8 kHz) | 26 | 0.711 | +0.038 / 3.06 (0.096) / −0.59 RAU | +0.037 / 2.93 (0.102) / −0.49 RAU |
| Pers RAU: Base + PTA(6, 8 kHz) | 26 | 0.714 | +0.037 / 2.97 (0.100) / −0.53 RAU | +0.036 / 2.88 (0.105) / −0.44 RAU |
| Pers RAU: PTA_SW + PTA124 + Unaided | 26 | 0.658 | +0.063 / 4.72 (0.041) / −0.73 RAU | +0.060 / 4.47 (0.047) / −0.66 RAU |
| Pers RAU: PTA_SW + PTA124 + Age + Un. | 26 | 0.678 | +0.071 / 5.70 (0.027) / −1.08 RAU | +0.071 / 5.64 (0.028) / −1.05 RAU |

*Note.* Base = PTA4 + age + unaided outcome (pPTA or RAU); PTA_SW = mean test-ear threshold across 0.25, 1.5, 4, and 8 kHz; PTA124 = mean test-ear threshold across 1, 2, and 4 kHz; Un. = unaided outcome. Negative ΔLOOCV indicates improved exact leave-one-out cross-validated RMSE. Maximum VIF ≤ 2.93 for high-frequency controls and ≤ 4.41 when age is added to speech-weighted PTA baselines.

### S6. Analytical equivalent-width equivalence between global NEA and local divisive normalization

To clarify why global NEA (Eq. 3) and local divisive normalization (Eq. 4) recover nearly interchangeable individual suppression parameters (BTNRH $\rho_s = 0.957$; UW $\rho_s = 0.756$) for stimuli up to 1 octave wide, consider the regime in which the Gaussian inhibitory kernel ($\sigma_{\mathrm{ERB}} = 3.40$ ERBs) is wider than the active peripheral excitation pattern (so that $\mathrm{E}_{\mathrm{WB,k}}$ approximates $\mathrm{N}_{\mathrm{sum}}$ across active channels) and channel rates lie well above the semi-saturation constant $\mathrm{s}_0 = 4.06$. Under those conditions, Eq. (4) simplifies to

$$N \approx C10^{g_{c,i}} N_{\mathrm{sum}} {W_{p_i}}^{-(p_i-1)}, \quad W_{p_i} = \left( \frac{{N_{\mathrm{sum}}}^{p_i}}{\Delta \mathrm{z} \sum_{\mathrm{k}=1}^{60} {\bar{s}_k}^{p_i}} \right)^{1/(p_i-1)}, \tag{S1}$$

where $W_{p\mathrm{i}}$ defines the order-$\mathrm{p_i}$ equivalent width of the excitation pattern in ERB units, whereas global NEA in Eq. (3) takes the identical power-law form $\mathrm{N} = \mathrm{C}\ 10^{\mathrm{gc,i}}\ \mathrm{N}_{\mathrm{sum}}\ W_\infty^{-\mathrm{wi}}$ using the large-p limit $W_\infty = \mathrm{N}_{\mathrm{sum}} / \max_{\mathrm{k}} \bar{\mathrm{s}}_{\mathrm{k}}$. Intuitively, both models divide summed specific loudness by a power of an equivalent excitation width (for $\mathrm{p_i} = 2$, $\mathrm{W}_2$ is the second-moment equivalent rectangular width). Evaluating the normative NH 1-kHz periphery confirms that peak channel activity exceeds $\mathrm{s}_0 = 4.06$ cleanly at Medium (CU 22.5: max $\bar{\mathrm{s}}_{\mathrm{k}} = 143.1$ for tones, 89.7 for 1-octave noise) and Loud (CU 32.5: 413.3 and 274.2) categories and remains several-fold above $\mathrm{s}_0$ even at Soft loudness (CU 12.5: 21.6 and 11.9, with $\mathrm{N}_{\mathrm{sum}} = 43.2$ and 67.4). At 1 kHz and 60 dB SPL, equivalent width expands from 2.25 ERB for a tone to 6.03 ERB for 1-octave noise under $W_\infty$, and from 3.47 to 7.34 ERB under $\mathrm{W}_2$. Consequently, stimuli of 1 octave or less cannot separate Eq. (3) from Eq. (4), whereas multi-octave stimuli wider than the finite inhibitory kernel (> 1.5 octaves) isolate the local spatial span of divisive normalization.
